# Sex- and anesthetic-dependent effects of electroconvulsive seizures during adolescence in male and female rats

**DOI:** 10.64898/2026.12.22.776018

**Authors:** Yaiza Jiménez-Marín, Francesca Sansó-Elle, Sandra Ledesma-Corvi, M. Julia García-Fuster

## Abstract

Electroconvulsive therapy (ECT) is used to treat mood disorders, but the contributions of stimulation intensity, sex, and anesthetic choice during adolescence remain poorly understood. This study investigated the behavioral and seizure effects of electroconvulsive stimulation (ECS) in adolescent male and female rats and assessed whether ketamine or propofol modified these outcomes. Rats received ECS at 35, 45, or 95 mA, ketamine or propofol, or combined anesthetic and ECS treatment. Seizure characteristics, loss of righting reflex (LORR), antidepressant-like effects, and cognitive performance were assessed. ECS seizure induction varied by sex and intensity: seizure incidence increased with current in males, whereas all females seized at 95 mA and nearly all at 35 and 45 mA. Higher intensities prolonged clonic and recovery phases. ECS exerted antidepressant-like effects as observed by reduced immobility and increased climbing in the forced-swim test, although these effects were transient. Ketamine and propofol produced dose- and sex-dependent LORR, with longer durations in females, but neither anesthetic altered the behavioral or cognitive outcomes measured. In combined-treatment experiments, ECS did not change LORR, while ketamine and propofol shortened seizure phases in males. ECS-antidepressant-like effects (i.e., reductions in forced-swim immobility) persisted in males receiving anesthetic and in females receiving propofol, but were not observed in ketamine-pretreated females. No short- or long-term cognitive impairment was detected in radial- or Barnes-maze testing respectively. These findings indicate that adolescent ECS produces antidepressant-like effects, with anesthetic modulation differing by sex and drug. These findings highlight the importance of considering biological sex and anesthetic selection when evaluating the behavioral and seizure-related effects of ECS during adolescence, particularly given the distinct interaction between ketamine and ECS observed in females.

## Introduction

Electroconvulsive therapy (ECT) is a fast-acting and efficacious treatment for resistant depression (Trifu et al., 2021; Subramanian et al., 2022), and while recommended in national and international guidelines (NICE guideline, 2022; Lam et al., 2023), and being safe and effective at early ages (systematic reviewed by Døssing and Pagsberg, 2021; Castaneda-Ramirez et al., 2022), it is underused in depression care (Mocking et al., 2026), and even unavailable or with limited accessibility for adolescent patients (Licht et al., 2024). Experts in the field propose that ECT should not be an alternative but a combined option with psychotherapy, antidepressants or lifestyle interventions in cases of severe and treatment-refractory depression (Faries et al., 2024; Wadhwa et al., 2025; Mocking et al., 2026). In order to help decrease the stigma associated with ECT treatment in the clinic, research aims at generating knowledge on how to improve treatment delivery, by maximizing efficacy while decreasing potential side effects (e.g., Landry et al., 2021; Nikolin et al., 2022).

In this context, ECT electrical dose, stimulus parameters and/or electrode placement is typically adjusted in clinical settings for each sex and different ages (e.g., Salvador Sánchez et al., 2017; Blanken et al., 2023), with females and younger patients requiring lower intensity charges to induce an effective seizure and therapeutic response (e.g., Sackheim et al., 1987; Rasimas et al., 2007; Peterchev et al., 2010; Güney et al., 2020). Interestingly, the impact of applying different stimulation parameters on the behavioral responses and efficacy induced by ECT is studied at the preclinical level in rodents through the induction of electroconvulsive seizures (ECS). The preclinical results thus far have replicated the clinical observations by showing sex- and age-differences in the antidepressant-like response of ECS, with females and adolescent rats needing lower dose intensities to induce efficacy than males and adult rodents; 95 mA for adolescent or adult male rats vs. 55 or 75 mA for adult females and no efficacy for adolescent females (García-Fuster and García-Sevilla, 2016; García-Cabrerizo et al., 2020; Ledesma-Corvi and García-Fuster, 2023a,b). Interestingly, reducing estrogen signaling, either by combining ECS with letrozole, an inhibitor of the biosynthesis of estrogens (Ledesma-Corvi and García-Fuster, 2023a), or by modulating estrogen receptors pharmacologically (Garau et al., 2026), enhanced the antidepressant-like potential of ECS, including that of adolescent females (Ledesma-Corvi and García-Fuster, 2023a; Garau et al., 2026). Against this background, and given the resistance of adolescent females to benefit from the effects of ECS, Study 1 tested the antidepressant-like efficacy of ECS at even lower dose intensities (i.e., 35 and 45 mA as compared to 95 mA) during adolescence. Antidepressant-like efficacy was screened under the stress of the forced-swim test, the goal standard screening tool in the industry for antidepressant-like responses (Slattery and Cryan, 2012), previously used to measure ECS’ efficacy in rodents (García-Cabrerizo et al., 2020; Ledesma-Corvi and García-Fuster, 2023a,b; Garau et al., 2026). Moreover, other studies evaluated the antidepressant-like efficacy of ECS through alternate behavioral tests (recently reviewed by Ning et al., 2026), and biological factors such as sex could influence the observed response (reviewed by Bogdanova et al., 2013), we tested whether other screening tests (Pannu and Agarwal, 2026) such as the sucrose splash (Isingrini et al., 2010; Hu et al., 2017; de la Rosa et al., 2024) or the novelty-suppressed feeding (Blasco-Serra et al., 2017) might better capture antidepressant-like efficacy in adolescent female rats. With Study 1 we aimed at optimizing the best parameters in terms of dose-intensity and behavioral platform for ECS’ antidepressant-like efficacy in adolescent male and female rats.

Together with changes in ECS’ parameters, the anesthetic drug used during treatment is considered another relevant factor that could affect the heterogeneity in efficacy and adverse responses (e.g., Franklin et al., 2017; Stein et al., 2020; reviewed by Ning et al., 2026). Previous studies from our group applied ECS in the absence of anesthesia (García-Fuster and García-Sevilla, 2016; García-Cabrerizo et al., 2020; Ledesma-Corvi and García-Fuster, 2023a,b,c; Garau et al., 2026), thus contributing to discriminate the effects induced exclusively by ECS vs. the ones mediated by anesthesia and/or their interaction. In this follow up study, since the conditions utilized for ECT in humans (i.e., induction of anesthesia, among other drugs administered) might interfere with the observed antidepressant efficacy (Franklin et al., 2017; Stein et al., 2020), and/or affect the emergence of side effects (i.e., changes in cognitive performance), we aimed at studying how anesthesia might interact with ECS’ efficacy and safety in adolescent rats of both sexes.

The selection of the anesthetic seemed key to the overall efficacy, and although all modern hypnotics may be used for the induction of anesthesia for ECT, some showed superior responses regarding seizure quality and/or differences in side effects (e.g., ketamine showed good seizure quality while alleviated cognitive impairment), and might be more appropriate for adolescents (e.g., ketamine, propofol, sevoflurane; Franklin et al., 2017; Stein et al., 2020). However, there is scarce specific knowledge as to what anesthetic should be used for improved efficacy and decreased side effects (e.g., of previous studies; Luo et al., 2012, 2014; Ren et al., 2018; Abelaira et al., 2022). Against this background, Study 2 aimed at characterizing the effects of different doses of ketamine or propofol (Ren et al., 2012) in adolescent rats of both sexes (i.e., onset and duration of loss of righting-reflex, LORR; antidepressant-like potential and impact on short and long-term cognitive performance). Then, Study 3 selected, for each biological sex, the optimal dose-intensity of ECS to induce efficacy (from Study 1) and a dose of anesthetic with a fast onset and short duration of LORR (from Study 2) to evaluate changes in efficacy and safety (i.e., cognitive performance) induced by ECS in anesthetized rats. Our general goal was to generate scientific knowledge personalized for each biological sex and age of study, in this particular case, targeted to adolescence, on the best parameters and settings to enhance ECS’ efficacy and safety. A preliminary report of a portion of this work was presented at the 2026 Society of Biological Psychiatry meeting (Jiménez-Marín et al., 2026).

## Methods

### Animals

A total of 316 adolescent Sprague-Dawley rats (162 males and 154 females) were used in three separate experiments, each divided in 2 sub-studies (Fig. 1). From those, Study 1 used 116 adolescent rats (59 males and 57 females) to explore how different dose intensities of ECS induced antidepressant-like efficacy in complementary behavioral tests (1.1: time-course effects in the forced-swim test; 1.2: sucrose preference test by the 2-bottle choice test and novelty suppressed feeding test). Study 2 used 90 rats (49 males and 41 females) to ascertain the behavioral responses induced by different anesthetic drugs (2.1: ketamine; 2.2: propofol) in adolescence. Finally, Study 3 evaluated the interaction of these anesthetic drugs (3.1: ketamine; 3.2: propofol) with the antidepressant-like efficacy and cognitive performance induced by ECS in adolescent rats (110 rats: 54 males and 56 females). Rats were bred and housed at the University of the Balearic Islands under controlled conditions (temperature: 22 °C; humidity: 70%; 12:12 h light/dark cycle) in standard cages with *ad libitum* access to a standard diet and tap water. All experimental procedures followed the ARRIVE guidelines (Percie du Sert et al., 2020) and the EU Directive 2010/63/EU of the European Parliament and of the Council. Experiments were performed after the necessary authorization by the Local Bioethical Committee (CEEA 233-03-24; University of the Balearic Islands) and the regional Government (SSBA 11/2024 AEXP; Conselleria Medi Ambient, Agricultura i Pesca, Direcció General Agricultura i Ramaderia, Govern de les Illes Balears). All procedures were completed during the light-period. In line with the 3Rs, efforts were directed towards minimizing the number of rats used, the number of procedures and their suffering.

**Fig. 1.**
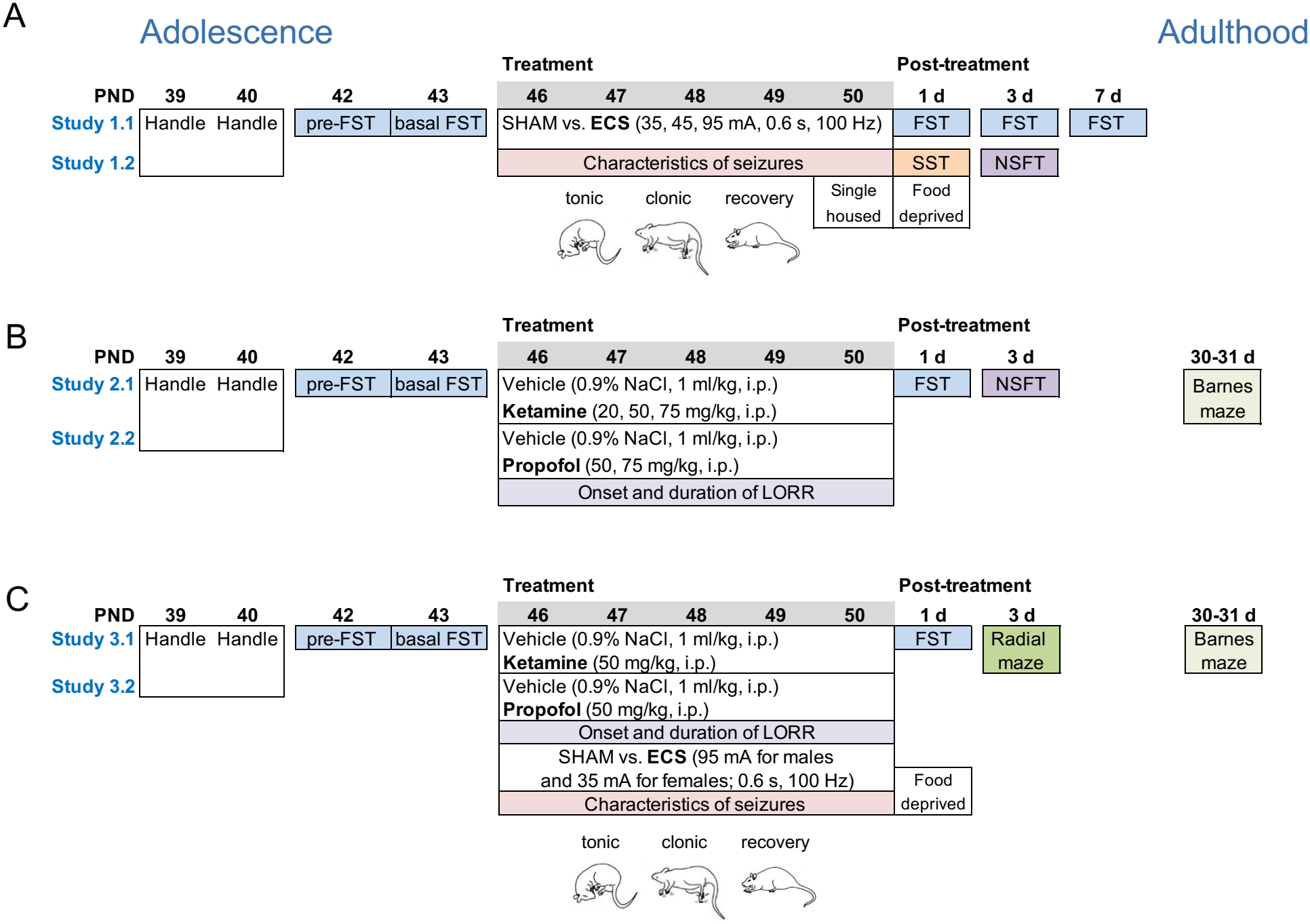
Experimental timelines. **A** Procedures followed to evaluate the antidepressant-like effect induced by different intensity doses of ECS (35, 45 or 95 mA; for 0.6 s, 100 Hz, 5 days, 1 dose/day vs. SHAM-treated rats) in male and female adolescent rats and as measured in the forced-swim test (1-, 3- and 7-days post-treatment; Study 1.1) or in the sucrose-splash (1-day post-treatment) or novelty-suppressed feeding test (3 days post-treatment; Study 1.2). **B** Procedures followed to measure the antidepressant-like effect and cognitive performance induced by adolescent ketamine (20, 50 and 75 mg/kg; Study 2.1) or propofol (50 and 75 mg/kg; Study 2.2) (vs. vehicle-treated rats; 5 days, i.p.) in male and female rats and as measured in the forced-swim test (1-day post-treatment), the novelty-suppressed feeding test (3-days post-treatment) or the Barnes maze (30- and 31-days post-treatment). **C** Procedures followed to measure the antidepressant-like effect and cognitive performance induced by ECS (females: 35 mA; males: 95 mA; for 0.6 s, 100 Hz, 5 days, 1 dose/day vs. SHAM-treated rats) in rats anesthetized with ketamine (50 mg/kg; Study 3.1) or propofol (50 mg/kg; Study 3.2) and as measured in the forced-swim test (1-day post-treatment), radial maze (3 days post-treatment) or the Barnes maze (30-31-days post-treatment). Basal performance in the forced-swim test was measured in all rats prior to treatment (PND 42-43). Seizures characteristics and/or the onset and duration of LORR were measured when appropriate. Abbreviations: d: day of post-treatment; ECS: electroconvulsive seizures; FST: forced-swim test; LORR: loss of righting reflex; NSFT; novelty-suppressed feeding test; PND: post-natal day; SST: sucrose splash test.

### Basal forced-swim test performance

Prior to any treatment, rats were tested during adolescence in the forced-swim test to obtain their basal levels of immobility, climbing or swimming (see Fig. 1; see García-Cabrerizo et al., 2020). The procedure consisted of a 15-min pre-test session (PND 42) in which rats were individually placed in water tanks (41 cm high x 32 cm diameter, 25 cm depth; 25 ± 1 °C), followed by a 5-min test session (24 h later on PND 43) that was videotaped. Videos were analyzed with Behavioral Tracker Software (CA, USA) to establish individual basal levels of performance (i.e., immobility: lack of movement except the one required to keep the rat’s nose above the water level, vs. active behaviors: climbing or swimming). Basal responses to the test were used to balance experimental groups based on performance, especially given the observed basal differences in immobility and swimming behavior (Supplementary Fig. S1).

### Adolescent treatment procedures

Depending on the experimental procedure (Studies 1-3; see Fig. 2), rats of both sexes were treated with ECS (vs. SHAM; Study 1; Fig. 1A), different anesthetics (ketamine or propofol vs. vehicle; Study 2; Fig. 1B) and/or their combination (Study 3; Fig. 1C) for 5 consecutive days during adolescence (PND 46-50). In particular, in Study 1, ECS was administered in different dose intensities (35, 45 or 95 mA) for 0.6 s at a frequency of 100 Hz square wave pulses and a pulse width of 0.6 ms. This was applied through earclip electrodes every day for a total of 5 days (1 shock/day) using a pulse generator (ECT Unit 7801; Ugo Basile, Italy). SHAM rats were connected to the electrodes with no electrical current (Fig. 1A). The intensity of 95 mA was selected from our own prior studies (García-Fuster and García-Sevilla, 2016) with proven antidepressant-like efficacy in adolescent male rats but not females (García-Cabrerizo et al., 2020; Ledesma-Corvi and García-Fuster, 2023a). Lower intensities (55 and 75 mA) induced antidepressant-like responses in adult female rats but still rendered inefficacious in adolescent females (Ledesma-Corvi and García-Fuster, 2023b). Given the need to adjust the intensity parameters by age and sex, with females and younger ages needing lower intensities (Rasimas et al., 2007; Peterchev et al., 2010; Salvador Sánchez et al., 2017; Güney et al., 2020; Blanken et al, 2023), in the present study we tested even lower intensities (35 and 45 mA). The number of rats that experimented a tonic-clonic seizure was calculated for each intensity tested, as well as, when appropriate, the length (s) of each phase, together with the recovery time (Fig. 1). For rats that seized, each time was calculated from the end of the prior phase (tonic-clonic-recovery) after ECS exposure (Fig. 1A). An average value for each rat that seized was utilized to calculate the mean value of all treatment days.

**Fig. 2.**
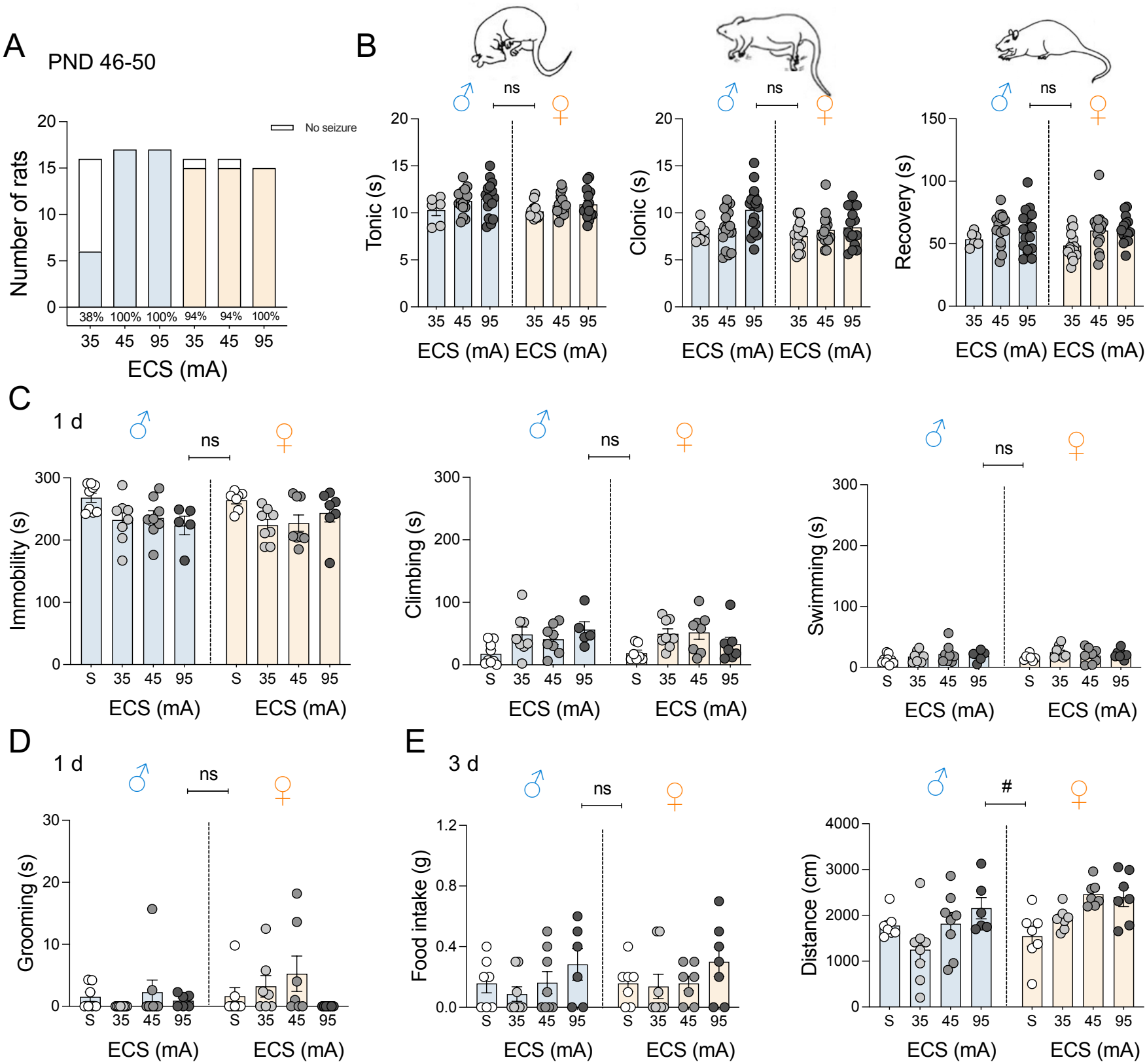
Seizure characteristics and antidepressant-like response induced by different intensity doses of ECS in male and female adolescent rats. A Number and percentage of rats experiencing seizures following ECS treatment at different dose-intensities (35, 45 or 95 mA; for 0.6 s, 100 Hz, 5 days, 1 dose/day). **B** Characteristics of the seizures induced by different intensities of ECS treatment in adolescent male and female rats; time (s) spent in tonic and clonic phases, or in recovery during ECS exposure across days of treatment. **C** Time (s) spent immobile, climbing or swimming as measured 1-day post-ECS treatment in the forced-swim test. Groups of treatment: SHAM-male (n = 9); 35 mA-male (n = 8); 45 mA-male (n = 8); 95 mA-male (n = 5); SHAM-female (n = 7); 35 mA-female (n = 7); 45 mA-female (n = 8); 95 mA-female (n = 7). Data with 3- and 7-days post-treatment is included in Supplementary Fig. S2. **D** Time (s) spent grooming as measured 1-day post-ECS treatment in the sucrose-splash test. **E** Food intake (g) and distance travelled (cm) as measured 3-days post-ECS treatment in the novelty-suppressed feeding test. Groups of treatment: SHAM-male (n = 7); 35 mA-male (n = 8); 45 mA-male (n = 8); 95 mA-male (n = 6); SHAM-female (n = 7); 35 mA-female (n = 7); 45 mA-female (n = 7); 95 mA-female (n = 7). Data from all graphs represent mean ± SEM of each particular measurement. Individual values are shown for each rat (symbols). Two-way ANOVAs (independent variables: Biological Sex, Dose intensity of ECS) were performed (see Supplementary Table S1 for more details). Significant effects of Biological Sex: # *p* < 0.05 when comparing male vs. female rats. Abbreviations: d: day of post-treatment; ECS: electroconvulsive seizures; PND: post-natal day.

In Study 2, adolescent rats of both sexes were daily treated (i.p.) for 5 days (PND 46-50) with ketamine (20, 50 or 75 mg/kg), propofol (50 or 75 mg/kg) or vehicle (0.9% NaCl, 1 ml/kg). The doses of anesthetics were selected from prior studies (e.g., Ren et al., 2018; Wang et al., 2024). On a daily basis, the onset and duration of the loss of righting reflex (LORR) was measured for each rat and treatment dose. With this information we calculated the % of rats that experienced LORR at each dose as well as the length of it. The idea was to find the optimal dose for each anesthetic to be used right before applying ECS and that will provide a short duration of LORR (Fig. 1B).

In Study 3, adolescent rats were anesthetized with either ketamine, propofol (selected doses of 50 mg/kg from Study 2) or vehicle, and 5 min later treated with the optimal dose of ECS personalized for each biological sex in Study 1 (95 mA for males and 35 mA for females) or SHAM. This experimental procedure was done for 5 consecutive days (PND 46-50), with one pre-treatment (anesthetic vs. vehicle) and treatment (ECS vs. SHAM) administration per day (Fig. 1C). As in Studies 1 and 2, the onset and duration of LORR as well as the characteristics of the induced seizures were measured daily.

### Antidepressant-like effects in adolescence

The antidepressant-like response of adolescent ECS at different dose-intensities (time-course response: 1-, 3- or 7-days post-treatment: Study 1.1; Fig. 1A) or 1-day post-treatment at the selected dose intensities for Studies 2 and 3 (Fig. 1B-C) was measured in the forced-swim test, a reliable screening test under stressful conditions (Slattery and Cryan, 2012). The process, which is routinely run in our lab (e.g., García-Cabrerizo et al., 2020; Ledesma-Corvi and García-Fuster, 2023a, 2023b; Garau et al., 2026), consisted of a 5-min test session, during which rats were individually placed in the same water tanks as described earlier, while being videotaped. Later on, videos were analyzed (Behavioral Tracker software, CA, USA) for reporting antidepressant-like responses (i.e., decreased immobility paired with increased active behaviors; climbing or swimming; García-Cabrerizo et al., 2020; Ledesma-Corvi and García-Fuster, 2023a, 2023b; Garau et al., 2026).

In an attempt to ascertain whether the forced-swim was the optimal test to measure ECS’ antidepressant-like efficacy, we also used two alternative behavioral procedures that capture different features associated with an antidepressant-like response (Study 1.2; Fig. 1A). In particular, rats were single housed right after the last treatment day on PND 50 so they could be tested 1-day post-treatment in the sucrose splash test (Fig. 1A), which measures self-care and motivational behavior by recording grooming responses after spraying a 10% sucrose solution onto the animal’s dorsal fur for 5 min (e.g., Isingrini et al., 2010; Hu et al., 2017; de la Rosa et al., 2024). Since applying the sucrose solution dirties the coat, it induces grooming behavior, and thus we measured the time (s) spent grooming as an index of self-care and motivational behavior. Later on, rats were food deprived for 48 h before the novelty-suppressed feeding test was measured 3 days post-treatment (Fig. 1A). This test could detect antidepressant-like responses under a stressful situation, generated by food deprivation (e.g., Bis-Humbert et al., 2020; Ledesma-Corvi et al., 2022; Jornet-Plaza et al., 2025). In particular, rats were individually placed in an open arena (60 cm x 60 cm, and 40 cm high) with three food pellets in the center, while they were allowed to freely explore the arena for 5 min under housing lighting conditions (for similar prior procedures see Bis-Humbert et al., 2020; Ledesma-Corvi et al., 2022; Jornet-Plaza et al., 2025). Sessions were videotaped to later blindly analyze latency (s) to food, food intake (g), and total distance explored (cm).

### Cognitive performance in adolescence

The 8-arm radial maze was utilized to test cognitive performance during adolescence 3 days post-treatment (Fig. 1C) as previously described (Hernández-Hernández et al., 2018b; Hernández-Hernández and García-Fuster, 2021). Rats were food deprived for 2 days prior to the test, since it requires motivation for food (Fig. 1C). The 8-arm radial maze (50 cm long x 12 cm wide; Panlab, SL, Barcelona, Spain) has 8 radial arms equally spaced. During testing, and thanks to external visual cues, rats were allowed to freely explore the maze during 10 min to find the food pellet located at the end of each arm. Performance was videotaped and animal movement was monitored via a digital video tracking system (LE 8300 with software SEDACOM v 1.3, Panlab, SL, Barcelona, Spain). The test was completed once rats visited all 8 arms or the duration of the test ended. The amount of time needed (min) and the number of errors committed (sum of reentered and non-visited arms) to complete the maze were used as an indicative of each rat’s spatial working memory performance.

### Long-term cognitive performance in adulthood

The long-term effects of the adolescent treatment (Study 2: anesthetics; Study 3: ECS + anesthetics interaction) on cognitive performance were evaluated in adulthood 30 and 31-days post-treatment in the Barnes maze (Ledesma-Corvi and García-Fuster, 2023a; Gálvez-Melero et al., 2025). The Barnes maze was initially developed to test hippocampal-dependent spatial learning and memory (Rosenzweig et al., 2003) and consists of a circular platform with 18 equally spaced holes around its perimeter, a target or escape box underneath one of the holes and visual or spatial cues to help locate the escape box. The test starts by habituating rats for 10 s to the maze by placing them in a black start chamber located at the center. The test was performed under a bright light (500 W), used as an aversive stimulus to motivate rats to quickly find the target given their expected agoraphobia. After lifting the chamber, rats had up to 90 s to find and enter the black escape box. Each testing day (30- or 31-day post-treatment; Fig. 1B-C), rats underwent 3 x 3 min training trials separated by 10 min. The trial ended when rats entered the target box or when the time was up. Rats were then placed in the target box and left there to habituate for 60 s, followed 10 min later by the actual test during which rats were allowed to find the target box by freely exploring the maze for 90 s. The time spent (s) to find the target as well as the time (s) needed to resolve the maze were used to measure spatial working memory performance (Jornet-Plaza et al., 2025; Gálvez-Melero et al., 2025).

### Data analysis and statistics

Data were plotted and analyzed with GraphPad Prism, Version 11 (GraphPad Software, San Diego, CA). Results are expressed as mean values ± standard errors of the mean (SEM) with individual symbols shown for each rat. Studies 1 and 2 were analyzed through two-way ANOVAs with biological sex (male vs. female rats) and treatment (either SHAM vs ECS or vehicle vs. anesthetic) as independent variables. These studies aimed at providing the optimal and personalized dose-intensity of ECS and dose and type of anesthetic to be combined during treatment for adolescent male and female rats. For Study 3 and since different ECS’ settings were used for each biological sex, statistical analyses were done for each biological sex separately. In particular, we evaluated data for each biological sex through Student *t*-tests (for LORR and seizure characteristics) or two-way ANOVAs with pre-treatment (anesthetic vs. vehicle) and treatment (ECS vs. SHAM) as independent variables. *Post-hoc* multiple comparisons were performed when appropriate. The level of significance was set at *p* ≤ 0.05. The experimental data that supports the findings of this study are published at the following data repository (CORA Repositori de Dades de Recerca; https://doi.org/10.34810/DATA4073).

## Results

### Dose-intensity and test-dependent effects of adolescent ECS treatment in male and female rats

#### Seizures characteristics during the adolescent treatment

ECS induced tonic-clonic seizures in a sex- and dose-intensity-dependent manner. The percentage of adolescent rats of each sex in which ECS induced seizures is shown in Fig. 2A. In adolescent male rats, while only 38% of rats showed tonic-clonic seizures after the 35-mA dose of ECS, all rats exposed to the dose intensities of 45 mA and 95 mA experienced a tonic-clonic seizure. In adolescent females, both 35 mA and 45 mA induced seizures in almost all rats (94%), while all rats exposed to the 95-mA dose seized. Interestingly, while the dose intensity of ECS impacted the number of rats that seized in a different proportion for males and females (Fig. 2A), no sex differences were observed in the characteristics of the seizures (Fig. 2B; Table S1). Significant main effects of ECS dose intensity were observed for clonic and recovery times (Table S1), driven by the fact that higher intensities induced longer clonic seizures (95 mA: +1.7 ± 0.6 s longer than 35 mA, *p* = 0.014) and longer recoveries (45 mA: +10.3 ± 4 s; 95 mA: +9.8 ± 4 s longer than 35 mA, *p* = 0.034 and *p* = 0.046 respectively) as observed by Dunnett’s multiple comparisons and independently of sex (no sex x dose interactions; see Table S1; Fig. 2B).

#### Antidepressant-like effects after the adolescent treatment

The results from Study 1.1 (Fig. 1A) showed significant main effects of treatment for immobility and climbing in the forced-swim test (Table 1) driven by the fact that adolescent ECS decreased immobility (35 mA: - 38.1 ± 11.0 s, *p* = 0.003; 45 mA: -34.6 ± 11.0 s, *p* = 0.008; 95 mA: -32.6 ± 12.0 s, *p* = 0.025) and increased climbing (35 mA: +30.1 ± 9.1 s, *p* = 0.004; 45 mA: +28.2 ± 9.1 s, *p* = 0.008; 95 mA: -+26.6 ± 9.8 s, *p* = 0.026) as compared to SHAM-treated rats and observed by Dunnett’s multiple comparisons. These effects were independently of sex (no main effect of sex and no sex x dose interactions; see Table S1; Fig. 2C). These effects dissipated 3- and 7-days post-treatment (Table S1 and Supplementary Fig. S2).

The sucrose splash test and the novelty suppressed feeding test were used to evaluate the antidepressant-like potential of ECS at different dose intensities in adolescent rats of both sexes. The results from the sucrose splash test showed no effect of biological sex, treatment or sex x treatment interaction as measured 1-day post-treatment (see Table S1 and Fig. 2D). As for the novelty suppressed feeding, while no significant changes were observed for food intake, an overall significant effect of biological sex was found for distance (cm) travelled, with females travelling +331 ± 137 cm more than males (Fig. 3E; Table 2). Moreover, a significant effect of treatment was found for distance (cm) travelled (Table 2) driven by the increase caused by adolescent ECS (45 mA: +477 ± 195 cm, *p* = 0.048; 95 mA: +614 ± 203 cm, *p* = 0.011) independently of sex (no sex x treatment interaction; Table S1).

**Fig. 3.**
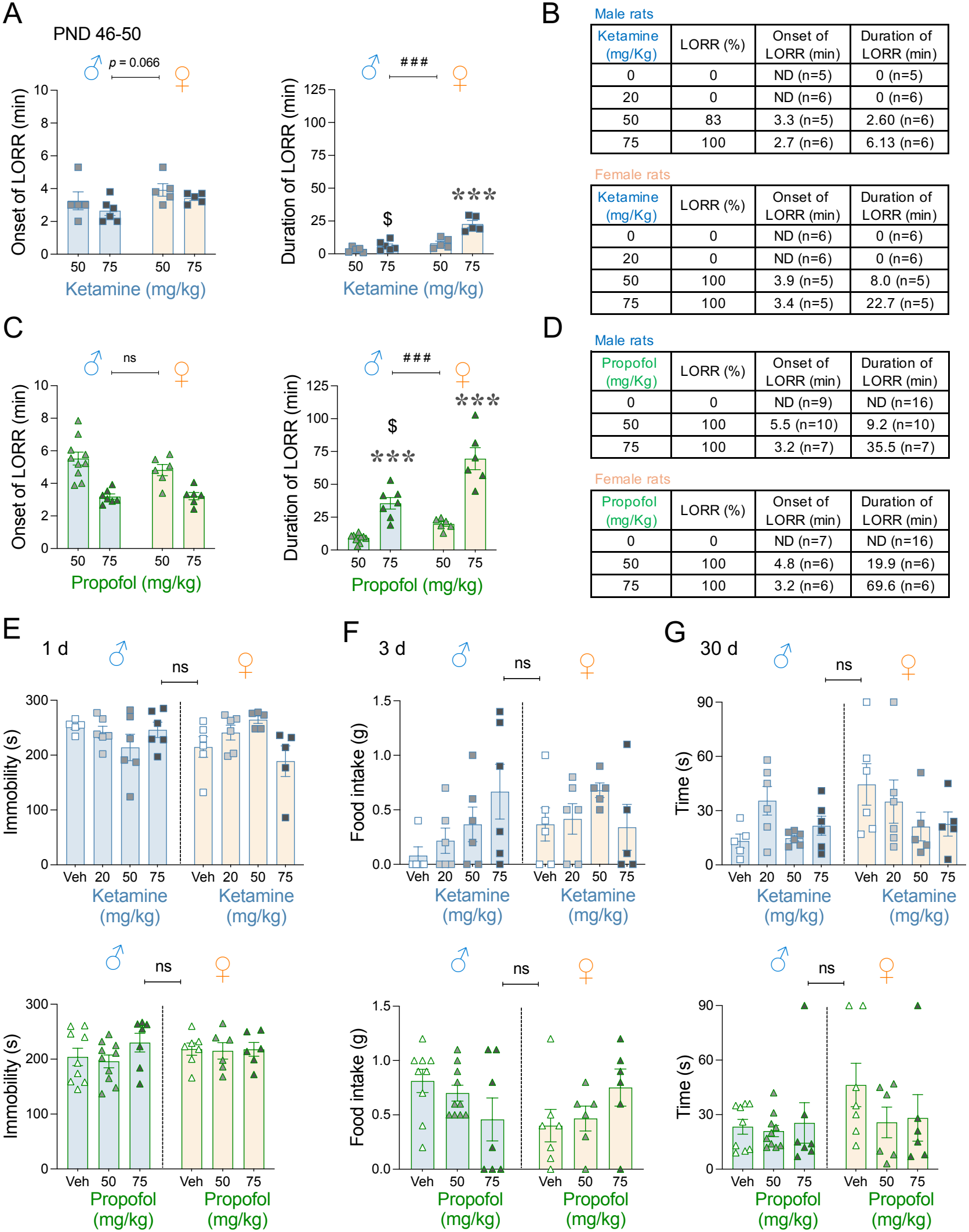
Dose-dependent effects induced by ketamine or propofol administration in male and female adolescent rats. Onset and duration of LORR (min) following **A-B** ketamine (20, 50 and 75 mg/kg, i.p.) or **C-D** propofol (50 and 75 mg/kg, i.p.) administration. **E** Immobility time (s) in the forced-swim test as measured 1-day post-treatment. Data with the time (s) spent climbing or swimming is included in Supplementary Fig. S3A-B. **F** Food intake (g) as measured in the novelty-suppressed feeding test 3 days post-treatment. Data with the latency to food (s) and distance (cm) is included in Supplementary Fig. S3C-D. **G** Time (s) to complete the Barnes maze test as measured 30 days post-treatment. Data with the time (s) to find the target as measured 30- and 31-days post-treatment as well as the time (s) to resolve the maze 31-days post-treatment is included in Supplementary Fig. S4. Groups of treatment for Study 2.1: Vehicle-male (n = 5); 20 mg/kg ketamine-male (n = 6); 50 mg/kg ketamine-male (n = 6); 75 mg/kg ketamine-male (n = 6); Vehicle-female (n = 6); 20 mg/kg ketamine-female (n = 6); 50 mg/kg ketamine-female (n = 5); 75 mg/kg ketamine-female (n = 5). Groups of treatment for Study 2.2: Vehicle-male (n = 9); 50 mg/kg propofol-male (n = 10); 75 mg/kg propofol-male (n = 7); Vehicle-female (n = 7); 50 mg/kg propofol-female (n = 6); 75 mg/kg propofol-female (n = 6). Data from all graphs represent mean ± SEM of each particular measurement. Individual values are shown for each rat (symbols). Two-way ANOVAs (independent variables: Biological Sex, Dose of anesthetic) were performed (see Supplementary Table S2 and S3 for more details). Overall significant effects of Biological Sex: ### *p* < 0.001 when comparing male vs. female rats. Tukey’s multiple comparisons tests when appropriate: \*\*\**p*<0.001 significant effects when comparing 75 mg/kg of the anesthetic treatment vs. 50 mg/kg; $*p* < 0.001 when comparing male and female rats treated with the same anesthetic dose. Abbreviations: d: day of post-treatment; LORR: loss of righting reflex; PND: post-natal day.

### Dose-dependent effects of adolescent treatment with different anesthetic drugs in male and female rats

#### Onset and duration of LORR during the adolescent treatment

Ketamine and propofol induced dose- and sex-dependent effects in adolescent rats. Fig. 3A and Fig. 1C show the onset and duration of LORR (min) induced by the doses of 50 and 75 mg/kg of ketamine or propofol respectively. The statistical results are shown in Supplementary Table S2. Fig. 2B and Fig. 2D show a summary with the percentage of rats that experienced LORR at each dose and the duration of each phase for each anesthetic drug. While 20 mg/kg of ketamine did not induce LORR in adolescent rats, the duration of LORR induced by ketamine was sex- and dose-dependent, as shown by the significant effect of sex (i.e., overall longer duration in females: +10.8 ± 1.8 min than males), dose of anesthetic (75 mg/kg induced longer LORR: +8.8 ± 1.8 min than 50 mg/kg) and sex x dose interaction (see Table S2). Tukey’s multiple comparisons revealed that females treated with 75 mg/kg of ketamine experienced longer LORR than males treated with the same dose (+16.6 ± 2.4 min; $*p* < 0.001) or than females treated with 50 mg/kg (+14.7 ± 2.5 min; \*\*\**p* < 0.001; Fig. 3A-B). As for propofol, there was a significant effect of the dose of anesthetic when measuring the onset of LORR, since the dose of 75 mg/kg of propofol induced overall faster onsets of LORR as compared to 50 mg/kg (-2.0 ± 0.3 min; Fig. 3C), an effect that was independent of biological sex (Table S2). Similar to ketamine, the duration of LORR induced by propofol was sex- and dose-dependent, as shown by the significant effect of sex (i.e., overall longer duration of LORR in females: +22.3 ± 4.2 min than males), dose of anesthetic (75 mg/kg induced longer LORR: +38.1 ± 4.2 min than 50 mg/kg) and sex x dose interaction (see Table S2). Tukey’s multiple comparisons revealed that 75 mg/kg of propofol induced longer LORR durations in males (+26.4 ± 5.5 min; \*\*\**p* < 0.001) and females (+49.7 ± 6.4 min; \*\*\**p* < 0.001) as compared to the dose of 50 mg/kg/kg (Fig. 3C-D). Moreover, female rats treated with 75 mg/kg of propofol experienced longer LORR than males treated with the same dose (+34.0 ± 6.2 min; $*p* < 0.001; Fig. 3C-D).

#### No antidepressant-like effects after the adolescent treatment

Adolescent ketamine or propofol treatment did not induce changes in the behavioral responses observed in the forced-swim test (1-day post-treatment) or novelty-suppressed feeding test (3-days post-treatment) in male and female rats (Fig. 3E-F, Table S2 and Fig. S3).

#### No long-term changes in adult cognitive performance after the adolescent treatment

Adolescent ketamine or propofol treatment did not induce long-term changes in cognitive performance as measured in the Barnes maze 30- and 31-days post-treatment in male and female rats (Fig. 3G, Table S3 and Fig. S4).

### Interaction of anesthetic drugs with the antidepressant-like efficacy and cognitive performance of adolescent ECS treatment in male and female rats

The last study selected the dose intensity of ECS of 35 mA to be administered in adolescent female rats and 95 mA for males. Moreover, the forced-swim test was selected to ascertain antidepressant-like efficacy. The same dose of the anesthetic drugs was selected for both sexes (50 mg/kg and for both drugs) given the fast onset of LORR and shorter duration of LORR as compared to higher doses. Thus, the results detailed below are presented for each sex separately.

#### No change in the expected onset and duration of LORR during the adolescent treatment

The daily combination of ketamine (Fig. 4A) or propofol (Fig. 4B) with ECS treatment (35 mA for females and 95 mA for males vs. SHAM) in adolescent rats did not alter the expected onset of LORR induced by the anesthetic drugs in male (ketamine: *t* = 0.70, *df* = 12, *p* = 0.499; propofol: *t* = 1.50, *df* = 13, *p* = 0.158) or female rats (ketamine: *t* = 0.91, *df* = 12, *p* = 0.380; propofol: *t* = 1.67, *df* = 10, *p* = 0.125). Similar results were observed for duration of LORR male (ketamine: *t* = 2.04, *df* = 12, *p* = 0.064; propofol: *t* = 1.01, *df* = 13, *p* = 0.333) or female rats (ketamine: *t* = 1.23, *df* = 12, *p* = 0.242; propofol: *t* = 0.99, *df* = 10, *p* = 0.345).

**Fig. 4.**
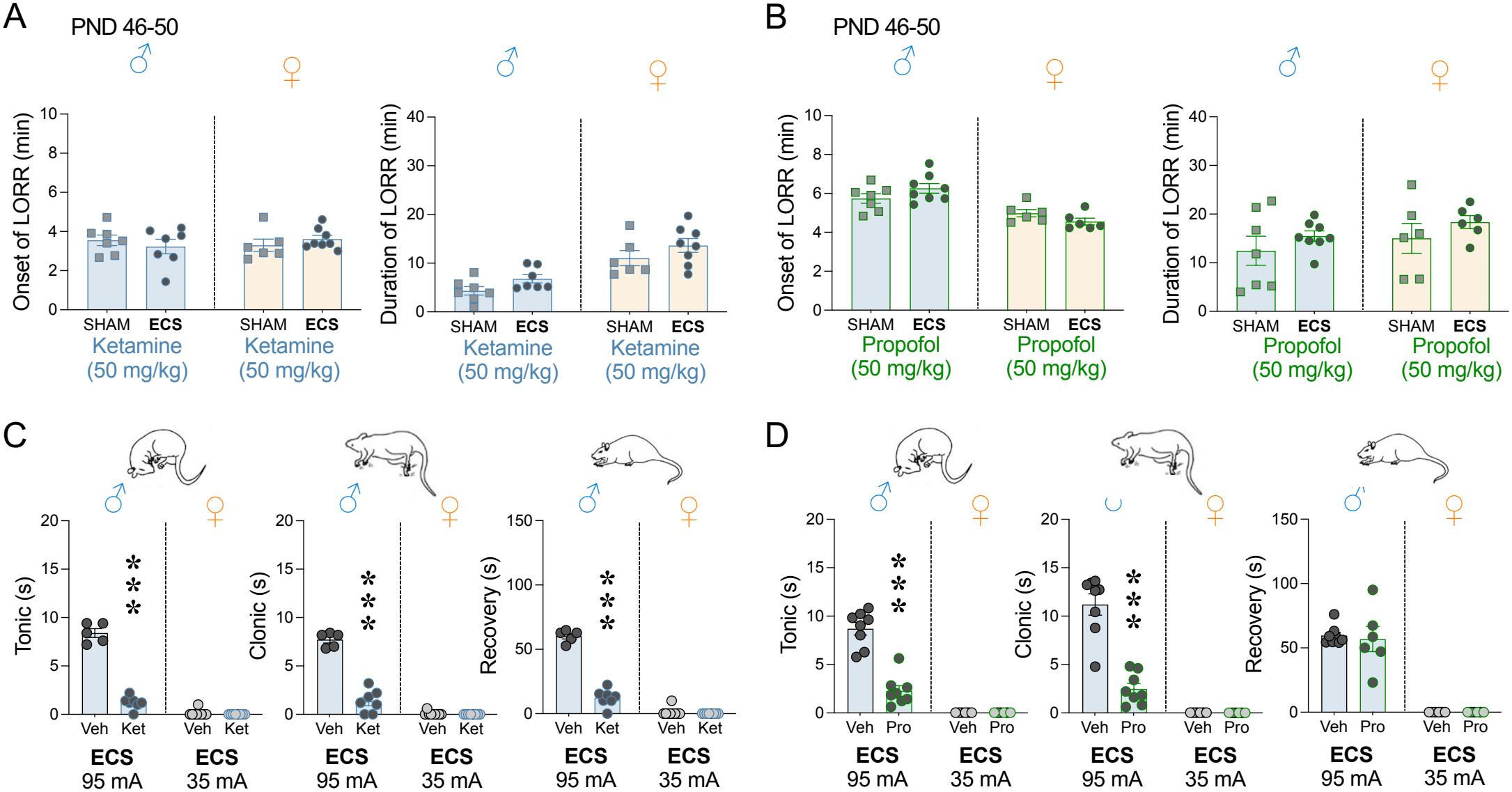
Seizure characteristics induced by ECS treatment in male and female adolescent rats anesthetized with ketamine or propofol. Onset and duration of LORR (min) induced by **A** ketamine (50 mg/kg, i.p.) or **B** propofol (50 mg/kg, i.p.) administration in rats treated with ECS (dose intensities: males: 95 mA; females: 35 mA; for 0.6 s, 100 Hz, 5 days, 1 dose/day vs. SHAM-treated rats). Characteristics of the seizures induced by ECS treatment in adolescent rats of each sex and anesthetized with **C** ketamine or **D** propofol; time (s) spent in tonic and clonic phases, or in recovery during ECS exposure across days of treatment. Groups of treatment for Study 3.1 (ketamine): Vehicle-SHAM-male (n = 7); Ketamine-SHAM-male (n = 7); Vehicle-ECS-male (n = 5); Ketamine-ECS-male (n = 7); Vehicle-SHAM-female (n = 9); Ketamine-SHAM-female (n = 6); Vehicle-ECS-female (n = 9); Ketamine-ECS-female (n = 8). Groups of treatment for Study 3.2 (propofol): Vehicle-SHAM-male (n = 8); Propofol-SHAM-male (n = 5); Vehicle-ECS-male (n = 7); Propofol-ECS-male (n = 8); Vehicle-SHAM-female (n = 6); Propofol-SHAM-female (n = 6); Vehicle-ECS-female (n = 6); Propofol-ECS-female (n = 6). Statistical analyses were performed through Student *t*-tests in male and female rats separately since different treatments were applied for each sex. \*\*\**p*<0.001 when comparing the effect of the anesthetic vs. vehicle in the same sex rats. Abbreviations: ECS: electroconvulsive seizures; Ket: ketamine; LORR: lost of righting reflex; PND: post-natal day; Pro: propofol; Veh: vehicle.

#### Altered seizures characteristics during the adolescent treatment

The daily combination of ketamine (Fig. 4C) or propofol (Fig. 4D) with ECS treatment (35 mA for females and 95 mA for males vs. SHAM) in adolescent rats altered the expected characteristics of the induced seizures. In adolescent male rats treated with ketamine, ECS showed decreased duration for the tonic (-7.2 ± 0.5 s; *t* = 15.09, *df* = 10, \*\*\**p* < 0.001), clonic (-6.4 ± 0.6 s; *t* = 10.67, *df* = 10, \*\*\**p* < 0.001) and recovery (-48.0 ± 3.6 s; *t* = 13.45, *df* = 10, \*\*\**p* < 0.001) phases (Fig. 4C). However, no significant differences were observed in females, mainly since 35 mA ECS did not (or barely) induce seizures in females (Fig. 4C). Similar effects were observed for the interaction of propofol with ECS, with significant decreases in the duration of the tonic (-6.4 ± 0.8 s; *t* = 7.56, *df* = 14, \*\*\**p* < 0.001) and clonic (-8.7 ± 1.2 s; *t* = 7.04, *df* = 14, \*\*\**p* < 0.001) seizures, but no changes in recovery time (-2.7 ± 8.9 s; *t* = 0.31, *df* = 12, *p* = 0.765) for male rats, plus a lack of effects in females (Fig. 4C).

#### Interaction of anesthesia with the expected antidepressant-like effect of ECS in adolescent rats

The pre-treatment of adolescent male rats with anesthetic drugs (ketamine, Fig. 5A; propofol, Fig. 5B) prior to ECS treatment (95 mA) did not alter the expected antidepressant-like effect induced by ECS (see Supplementary Table 4 for the significant effects of treatment, but no pre-treatment x treatment interactions). The results showed the expected overall decreases in immobility for adolescent male rats treated with ECS as compared to SHAM and independently of being or not anesthetized (Fig. 5A-B; Supplementary Table S4). A similar lack of interaction was observed for adolescent female rats anesthetized with propofol and treated with 35 mA ECS, where only the antidepressant-like effects of ECS was present (Fig. 5B; Supplementary Table S4). However, anesthetizing rats with ketamine interacted with the antidepressant-like response of ECS in adolescent females by impeding its effect (Fig. 5A; Supplementary Table S4). Tukey’s multiple comparisons test revealed a significant decrease in immobility (s) in the forced-swim test induced by ECS (Veh-ECS) as compared to Veh-SHAM (-21.4 ± 5.8 s; \*\**p* = 0.006; expected antidepressant-like response) and Ket-ECS (-25.69 ± 6.1 s; $*p* = 0.001; ketamine impeded ECS’ effects) (Fig. 5A).

**Fig. 5.**
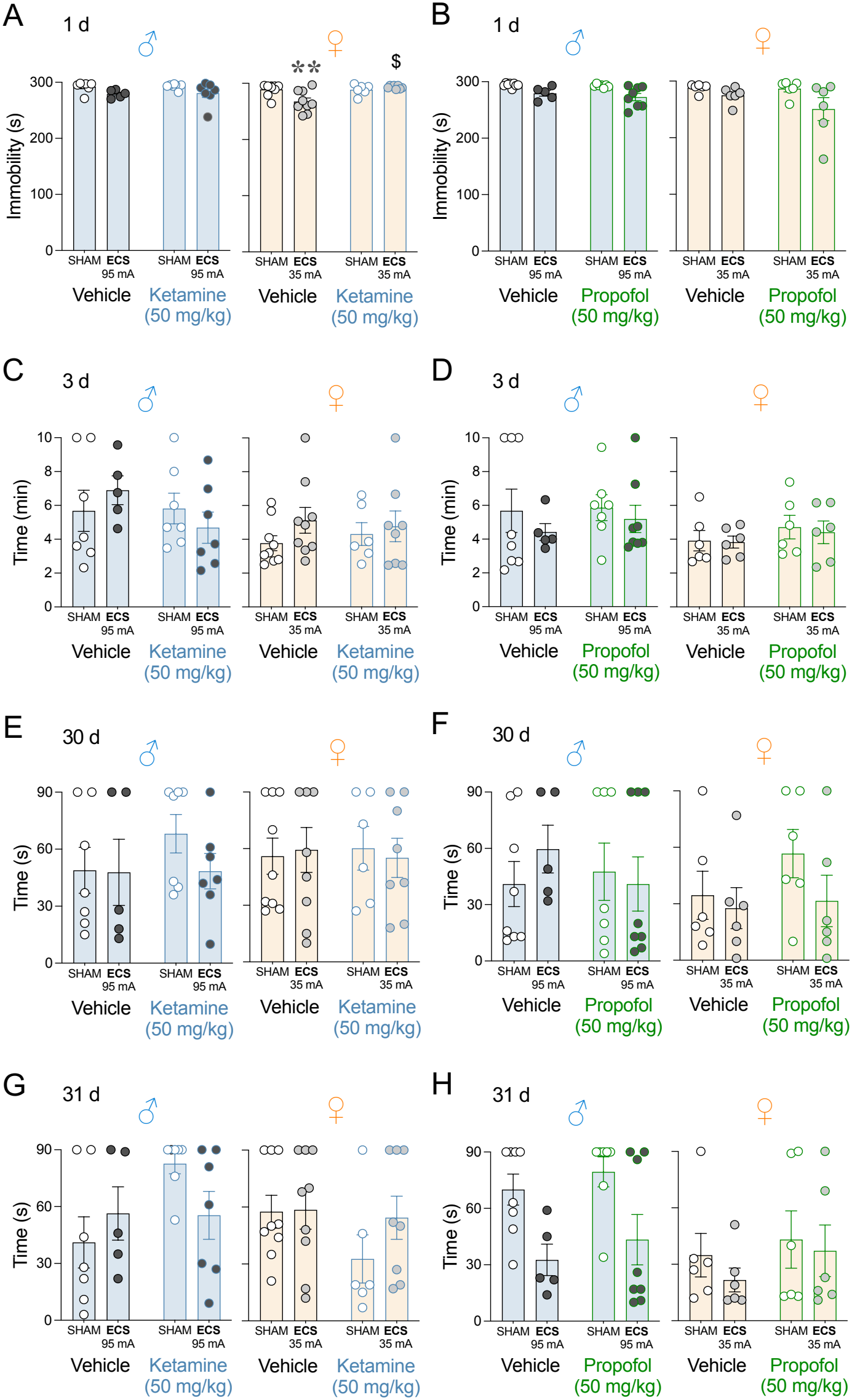
Antidepressant- and cognitive-like effects induced by ECS treatment in male and female adolescent rats anesthetized with ketamine or propofol. Immobility (s) induced by ECS treatment (dose intensities: males: 95 mA; females: 35 mA; for 0.6 s, 100 Hz, 5 days, 1 dose/day vs. SHAM-treated rats) in adolescent rats of each sex and anesthetized with **A** ketamine (50 mg/kg, i.p.) or **B** propofol (50 mg/kg, i.p.) and measured 1-day post-treatment in the forced-swim test. Time (min) needed to complete the 8-arm radial maze as measured 3-days post-treatment in adolescent rats treated with ECS and anesthetized with ketamine **C** or propofol **D**. Data with the number of errors is included in Supplementary Fig. S5. Time (s) required to complete the Barnes maze as measured **E-F** 30- or **G-H** 31-days post-treatment in rats treated with ECS and ketamine or propofol respectively. Data with the time (s) to find the target as measured 30- and 31-days post-treatment for each anesthetic drug tested is included in Supplementary Fig. S4. Groups of treatment for Study 3.1 (ketamine): Vehicle-SHAM-male (n = 7); Ketamine-SHAM-male (n = 7); Vehicle-ECS-male (n = 5); Ketamine-ECS-male (n = 7); Vehicle-SHAM-female (n = 9); Ketamine-SHAM-female (n = 6); Vehicle-ECS-female (n = 9); Ketamine-ECS-female (n = 8). Groups of treatment for Study 3.2 (propofol): Vehicle-SHAM-male (n = 8); Propofol-SHAM-male (n = 5); Vehicle-ECS-male (n = 7); Propofol-ECS-male (n = 8); Vehicle-SHAM-female (n = 6); Propofol-SHAM-female (n = 6); Vehicle-ECS-female (n = 6); Propofol-ECS-female (n = 6). Two-way ANOVAs (independent variables: Pre-treatment, Treatment) were performed (see Supplementary Tables S4 and S5 for more details). Tukey’s multiple comparisons tests when appropiate: \*\**p* = 0.006 when comparing Vehicle-ECS-female vs. Vehicle-SHAM-female; $*p* = 0.001 when comparing Ketamine-ECS-female vs. Vehicle-ECS-female. Abbreviations: d: day of post-treatment; ECS: electroconvulsive seizures.

#### No change in the cognitive response in the radial maze by the adolescent treatment

The combined treatment of an anesthetic drug (ketamine or propofol) with ECS (vs. SHAM) in adolescent rats did not induce changes in cognitive performance as measured in the radial maze 3 days post-treatment (Fig. 5C-D, Supplementary Fig. S5 and Table S4).

#### Long-term cognitive performance in the Barnes maze

The combined treatment of an anesthetic drug (ketamine or propofol) with ECS (vs. SHAM) during adolescence did not induce significant changes in cognitive performance as measured in the radial maze 30- and 31-days post-treatment (Fig. 5E-F, Supplementary Fig. S6 and Table S5). It is worth remarking the significant effect of treatment (ECS vs. SHAM) observed in male rats in terms of time (s) to find the target and to resolve the maze as measured 31 days-post-treatment, suggesting that adolescent ECS could have a beneficial long-term impact in spatial memory.

## Discussion

The present study investigated the effects of different ECS intensities and anesthetic treatments during adolescence in male and female rats, with particular emphasis on their acute antidepressant-like effects, seizure characteristics, and potential short- and long-term cognitive consequences. Furthermore, it explored whether anesthetizing animals with ketamine or propofol prior to ECS could modify its behavioral efficacy or cognitive outcomes. Overall, our findings demonstrate that adolescent ECS induces antidepressant-like behavioral responses that are dependent on stimulation intensity and biological sex in terms of seizure induction. Moreover, the administration of anesthetic drugs, such as ketamine or propofol, produces distinct dose- and sex-dependent effects on the duration of LORR. Importantly, the interaction between these anesthetic drugs and ECS revealed that ketamine, but not propofol, interfered with the antidepressant-like effects of ECS in adolescent female rats. These findings highlight the importance of considering both biological sex and anesthetic selection when investigating the effects of ECS during adolescence. Overall, these results are particularly relevant considering that the use of ECT in younger populations remains comparatively understudied and that the influence of anesthetic agents on treatment outcomes during brain development has received limited attention (Benson and Seiner, 2019; Døssing and Pagsberg, 2021).

### Sex- and intensity-dependent effects of adolescent ECS

One of the main findings of the present study is that the seizure-inducing efficacy of ECS during adolescence depends on both stimulation intensity and biological sex. Although increasing ECS intensity resulted in a greater proportion of animals experiencing tonic-clonic seizures in both sexes, male rats appeared to be less sensitive to the lower stimulation intensity compared with female rats. Nevertheless, no significant sex differences were observed in the characteristics of the induced seizures; increasing stimulation intensity was associated with longer clonic seizures and recovery times, independently of sex. These findings suggest that biological sex may influence the threshold for seizure induction during adolescence, without necessarily modifying the temporal characteristics of seizures once induced. This distinction is particularly relevant when considering the selection of ECS parameters in preclinical studies, as the same stimulation intensity may not produce equivalent seizure-inducing efficacy in males and females. Consequently, the use of sex-specific stimulation intensities may be important to achieve comparable seizure induction across sexes. Nevertheless, further electrophysiological investigations would be required to determine whether the differences observed reflect genuine sex differences in seizure threshold or additional factors influencing the behavioral expression of ECS-induced seizures.

### Antidepressant-like effects of ECS during adolescence

Regarding the behavioral consequences of ECS, our results demonstrate that adolescent ECS produces an antidepressant-like response in the forced-swim test, characterized by reduced immobility and increased climbing behavior. Interestingly, these effects were observed across all three stimulation intensities and were independent of biological sex. The behavioral effects were transient, as they were no longer detected when animals were evaluated 3- and 7-days after treatment, as previoulsy reported (García-Cabrerizo et al., 2020; Ledesma-Corvi and García-Fuster, 2023a,b; Garau et al., 2026). These findings suggest that ECS can induce rapid but short-lasting antidepressant-like effects during adolescence, regardless of stimulation intensity within the range investigated. The present findings should be considered in the context of previous studies from our group investigating sex- and age-dependent responses to ECS in rats. For example, García-Cabrerizo et al. (2020) demonstrated that repeated ECS at 95 mA induced antidepressant-like effects in adolescent and adult male rats, whereas the same stimulation parameters were ineffective or even detrimental in female rats. Later on, Ledesma-Corvi and García-Fuster (2023b) demonstrated that reducing ECS intensity to 55 or 75 mA was insufficient to induce antidepressant-like effects in adolescent female rats, despite producing beneficial responses in adult females. Interestingly, our present findings demonstrate that an even lower stimulation intensity (35 mA) induced an antidepressant-like response in adolescent females. These observations suggest that the relationship between ECS intensity and antidepressant-like efficacy during adolescence may be particularly complex and potentially non-linear. Collectively, these findings reinforce the importance of considering both age and biological sex when optimizing ECS parameters and suggest that stimulation protocols should be individually characterized rather than directly extrapolated between males and females.

The relationship between seizure characteristics and antidepressant-like behavioral responses is another important consideration. In the present study, all three ECS intensities produced comparable antidepressant-like effects in the forced-swim test, despite substantial differences in the proportion of animals experiencing seizures at the lowest intensity. This observation suggests that the behavioral effects of ECS may not be directly proportional to the probability of observing a tonic-clonic seizure or to the duration of its different phases. In agreement with this possibility, the antidepressant-like and anticonvulsant effects of ECS in rats can be dissociated, with different stimulation thresholds underlying distinct behavioral and seizure-related outcomes (e.g.., Lloyd and Sattin, 2015). Thus, our findings further support the notion that the behavioral consequences of ECS cannot be explained exclusively by the observable characteristics of the induced seizure.

Interestingly, the beneficial effects of ECS were only observed in the forced-swim test as other behavioral tests showed no changes. Thus, the absence of significant effects indicates that the behavioral consequences of adolescent ECS may differ depending on the behavioral domain assessed. While the forced-swim test detected changes in active coping-related behavior (i.e., increased climbing behavior), ECS did not produce detectable changes in grooming behavior, an outcome commonly associated with self-care and motivational aspects of depressive-like behavior (Isingrini et al., 2010). Similarly, in the novelty-suppressed feeding test, ECS increased the distance travelled at the higher stimulation intensities, independently of sex, without affecting food intake. This observation suggests that ECS may influence exploratory or locomotor responses in a novel environment, which should be considered when interpreting behavioral changes in tests involving motivational or anxiety-related components. Notably, these effects were observed 3-days post-treatment when changes induced by ECS were no longer present in the forced-swim test. The absence of a persistent effect in these behavioral paradigms may reflect the specific developmental stage, stimulation protocol, and experimental conditions employed, such as the use of naïve rats instead of a validated animal model of adolescent depression. In this context, the antidepressant-like effects observed in the forced-swim test should be interpreted in the context of the broader behavioral profile rather than as evidence of a generalized improvement across all behavioral domains, in line also with the preclinical literature indicating that ECS produces behavioral effects that depend on stimulation parameters and the experimental paradigm employed (reviewed by Ning et al., 2026).

### Sex- and dose-dependent anesthetic effects of ketamine and propofol

Another important aspect of the present study concerns the effects of ketamine and propofol administration during adolescence. Both anesthetic drugs induced LORR in a dose-dependent manner, although their effects differed considerably according to biological sex. Ketamine administration at 20 mg/kg was insufficient to induce LORR, whereas the higher doses produced a clear increase in LORR duration. Females exhibited longer LORR durations than males, particularly following administration of 75 mg/kg ketamine. A similar pattern was observed with propofol, for which the higher dose induced faster LORR onset and substantially prolonged its duration. Again, female rats displayed longer LORR than males, with the most pronounced differences observed at 75 mg/kg. Our results indicate that adolescent males and females differ in their behavioral sensitivity to anesthetic administration, particularly in terms of the duration of the anesthetic response. Importantly, the sex differences were more evident in LORR duration than in onset, suggesting that biological sex may differentially influence the temporal profile of anesthetic effects during adolescence. These findings are consistent with previous preclinical observations indicating that biological sex can influence anesthetic sensitivity and recovery (e.g., Winters et al., 1986; Mansouri et al., 2019) probably related to differences in anesthetic absorption and pharmacokinetics. Our findings extend these observations by demonstrating that sex-related differences in anesthetic responses are also evident during adolescence and can be detected with both ketamine and propofol. However, the mechanisms underlying these differences remain unknown. Developmental differences in drug distribution, metabolism, receptor expression, and neuronal sensitivity could potentially contribute to the longer LORR observed in females. Importantly, LORR is a behavioral indicator of loss of consciousness or a defined anesthetic state rather than a direct measurement of anesthetic plasma concentration or brain exposure. Therefore, pharmacokinetic and pharmacodynamic studies will be required to determine the contribution of these factors.

Despite these pronounced effects on LORR, neither ketamine nor propofol induced detectable antidepressant-like behavioral changes when administered alone, as assessed in the forced-swim test 1-day post-treatment or in the novelty-suppressed feeding test 3-days post-treatment. Furthermore, neither anesthetic treatment produced significant long-term alterations in spatial learning and memory, as evaluated using the Barnes maze approximately one month after treatment. These observations are particularly relevant because ketamine has been extensively investigated for its rapid antidepressant properties, although with lower non-anesthetic doses (e.g., Zanos and Gould, 2018; Krystal et al., 2024), and proven also during adolescence (e.g., Ledesma-Corvi et al., 2022; Jornet-Plaza et al., 2025). In the present experimental conditions, adolescent ketamine treatment did not produce detectable antidepressant-like effects. Similarly, propofol did not modify the behavioral outcomes evaluated. Thus, the present findings suggest that the effects of these anesthetic agents, when administered alone at the doses investigated, were primarily reflected in their anesthetic properties rather than in detectable changes in the behavioral measures assessed.

### Interaction between anesthetic drugs and the antidepressant-like effects of ECS

A central objective of this study was to determine whether anesthetic administration could interfere with the behavioral efficacy of ECS. Interestingly, the results revealed a drug- and sex-dependent interaction. In adolescent male rats, neither ketamine nor propofol modified the antidepressant-like effects induced by ECS, as evidenced by the persistence of reduced immobility following ECS treatment irrespective of anesthetic pretreatment. A similar pattern was observed in female rats pretreated with propofol, in which ECS retained its antidepressant-like behavioral effects. However, ketamine pretreatment in female rats prevented the expected reduction in immobility induced by ECS. This finding represents one of the most relevant observations of the present study, as it suggests that ketamine may interfere with the antidepressant-like efficacy of ECS in a sex-dependent manner during adolescence. The differential interaction between ketamine and propofol is particularly interesting considering their distinct pharmacological mechanisms. Ketamine primarily modulates glutamatergic neurotransmission through NMDAR antagonism, whereas propofol enhances GABAergic inhibition through GABA-A receptor potentiation. Given that ECS induces widespread neuronal activation and changes in synaptic plasticity, it is plausible that the two anesthetic agents differentially influence the neuronal processes involved in the behavioral response to ECS (e.g., Luo et al., 2012, 2014; Ren et al., 2018). In this context, ketamine-induced modulation of glutamatergic neurotransmission may be particularly relevant. According to the disinhibition hypothesis, ketamine blocks a subset of NMDARs located on GABAergic interneurons, resulting in increased glutamatergic activity and downstream activation of synaptic plasticity-related pathways (Luscher et al., 2020). Because ECS also produces substantial changes in neuronal activity and synaptic plasticity, the simultaneous administration of ketamine and ECS could potentially modify the neurobiological processes triggered by stimulation. However, whether this interaction results from excessive or altered glutamatergic signaling, changes in inhibitory neurotransmission, or other downstream mechanisms remains to be established. Importantly, the absence of an interaction in males and its presence in females suggests that biological sex may influence the response to the combined treatment. Differences in glutamatergic and GABAergic neurotransmission, hormonal regulation, or developmental maturation of neuronal circuits could potentially contribute to this observation. Nevertheless, these possibilities remain hypothetical, as the present study did not include neurochemical or molecular assessments. Future investigations examining sex-dependent changes in NMDAR signaling, BDNF expression, mTOR activation, and inhibitory neurotransmission following combined ketamine and ECS treatment may help clarify the underlying mechanisms.

The clinical literature on anesthetic selection during ECT provides an additional perspective. Ketamine has been investigated as an alternative anesthetic or adjunct to propofol, partly because of its potential antidepressant properties and its ability to modify seizure characteristics. Nevertheless, clinical findings regarding its capacity to enhance ECT efficacy have been inconsistent (Fernie et al., 2017; Zhang et al., 2017; Ainsworth et al., 2020). For example, a randomized controlled trial found no significant superiority of ketamine in improving clinical outcomes (Anderson et al., 2017), and a meta-analysis reported that ketamine could increase seizure duration, but did not demonstrate a consistent enhancement of the antidepressant efficacy of ECT (McGirr et al., 2015). These clinical findings are relevant because they indicate that the pharmacological properties of ketamine do not necessarily translate into enhanced antidepressant outcomes when it is administered in the context of ECT. Nevertheless, the present study provides a different and potentially important observation: rather than enhancing or leaving ECS efficacy unchanged, ketamine prevented the expected antidepressant-like response in adolescent females. This discrepancy may reflect differences in developmental stage, sex, dose, treatment schedule, and the pharmacological context in which ketamine was administered. Importantly, our findings cannot be directly extrapolated to clinical ECT in adolescents, but they highlight the need to investigate anesthetic-related interactions in a sex-specific manner. Moreover, the absence of changes in LORR onset and duration following combined anesthetic and ECS treatment suggests that the behavioral interaction observed in females cannot be readily explained by a detectable modification of the anesthetic response itself. Instead, it may reflect an interaction between the pharmacological effects of ketamine and the neuronal processes associated with ECS-induced behavioral changes.

### Effects of anesthetic drugs on ECS-induced seizure characteristics

In addition to modifying the behavioral response to ECS, anesthetic pretreatment also altered the characteristics of ECS-induced seizures. Specifically, both ketamine and propofol reduced the duration of tonic and clonic seizure phases in adolescent male rats. Ketamine additionally reduced recovery time, whereas propofol did not produce a significant change in this parameter. Interestingly, these effects were not observed in females. However, this absence of significant changes should be interpreted cautiously, particularly because the lower ECS intensity selected for females (35 mA) induced seizures in relatively few animals in the initial dose-response experiment. Consequently, the reduced opportunity to detect changes in seizure characteristics may have contributed to the absence of statistically significant effects in females. Overall, these results indicate that anesthetic administration can modify the temporal characteristics of ECS-induced seizures, although the magnitude and nature of these effects appear to depend on biological sex and the stimulation parameters employed.

Importantly, despite the changes in seizure characteristics induced by anesthetic pretreatment, the antidepressant-like effects of ECS were generally preserved. This was the case in males treated with either anesthetic and in females receiving propofol. Therefore, the reduction in seizure duration observed following anesthetic administration does not necessarily translate into a loss of antidepressant-like efficacy. Nevertheless, the specific interaction between ketamine and ECS in females indicates that seizure characteristics alone may not fully explain the behavioral consequences of combined treatment. This distinction reinforces the importance of evaluating both electrophysiological or behavioral seizure parameters and subsequent behavioral outcomes when investigating the effects of anesthetic agents on ECS. This observation is consistent with prior studies that demonstrated that antidepressant-like and anticonvulsant effects of ECS can be dissociated (e.g., Lloyd and Sattin, 2015). Taken together, these findings suggest that seizure duration alone may not be a sufficient predictor of subsequent behavioral outcomes.

### Cognitive consequences of adolescent ECS and anesthetic exposure

Regarding cognitive outcomes, the present study provides no evidence of significant short- or long-term cognitive impairment following adolescent exposure to ketamine, propofol, or their combination with ECS. Neither anesthetic treatment alone nor the combined administration of anesthetics and ECS produced significant changes in spatial learning and memory in the radial maze or Barnes maze. These findings are relevant given the importance of evaluating potential neurocognitive consequences of interventions applied during adolescence, a developmental period characterized by ongoing maturation of neural circuits involved in learning and memory. Notably, an overall treatment effect was observed in male rats in the Barnes maze at the long-term assessment, with ECS-treated animals showing differences in the time required to find the target and complete the task. Although this observation raises the possibility of a beneficial long-term effect of adolescent ECS on spatial memory as previously described in our recent study (Ledesma-Corvi and García-Fuster, 2023a), it should be interpreted cautiously, as the broader analysis did not reveal consistent evidence of cognitive enhancement across the different experimental conditions and assessments. Previous studies have shown that ECS can stimulate hippocampal neurogenesis (e.g., Madsen et al., 2000), providing a potential neurobiological basis for changes in hippocampal-dependent behavior. In this context, Malberg et al. (2000) demonstrated that ECS increased neurogenesis in the dentate gyrus of adult rats, with newly generated cells surviving for several months. Interestingly, similar neurogenic responses occur following ECS during adolescence (e.g., García-Cabrerizo et al., 2020; Ledesma-Corvi and García-Fuster, 2023c), although whether they contribute to the cognitive effects observed in our study remains to be investigated. Overall, the absence of consistent cognitive impairments following adolescent exposure to ECS, ketamine, or propofol is encouraging. However, additional studies incorporating broader cognitive assessments and neurobiological analyses will be necessary to establish the long-term consequences of these interventions during brain development. The absence of significant alterations at the selected assessment time points does not exclude the possibility of more subtle or delayed changes.

### Limitations and future directions

Several limitations should be considered when interpreting these findings. First, the behavioral assessment of antidepressant-like efficacy relied primarily on the forced-swim test, and the absence of consistent effects in other behavioral paradigms highlights the importance of incorporating additional measures to characterize the broader behavioral consequences of ECS. Second, the mechanisms underlying the sex-dependent effects of anesthetic drugs and their interaction with ECS remain unknown. The inclusion of neurochemical, molecular, hormonal, and electrophysiological analyses in future studies could help clarify these interactions. Third, the differences in ECS intensity selected for males and females, although based on the initial dose-response findings, should be considered when interpreting sex comparisons in the combined-treatment experiments. Finally, the absence of significant cognitive changes should be interpreted within the specific behavioral paradigms and time points investigated, rather than as evidence that adolescent exposure to these treatments has no potential neurodevelopmental consequences.

### Conclusions

In conclusion, our study demonstrates that ECS during adolescence produces acute antidepressant-like behavioral effects in male and female rats, with seizure induction being dependent on both stimulation intensity and biological sex. Ketamine and propofol display distinct dose- and sex-dependent anesthetic profiles and can modify the characteristics of ECS-induced seizures. Most importantly, ketamine, but not propofol, prevents the expected antidepressant-like behavioral response to ECS in adolescent female rats, suggesting a specific interaction between ketamine and ECS that is dependent on biological sex. Despite these interactions, no consistent short- or long-term cognitive impairments were detected following the treatments. Collectively, these findings emphasize the importance of considering biological sex and anesthetic selection when investigating the therapeutic-like effects and potential consequences of ECS during adolescence.

## Acknowledgments

The authors would like to thank Neus Mateu Mercader who helped with procedural assistance (TECH-2023 from «CONSCIENCIA IdISBa: consolidar la ciència IdISBa», funded by ITS2023-057). Moreover, the authors acknowledge the veterinarian Teresa de Francisco, from the Serveis Cientificotècnics (SCT), ASESC, of the University of the Balearic Islands (UIB), for breeding and supervising the animals used in this experiment.

## Contributors

**Yaiza Jiménez-Marín** - Data Curation; Formal Analysis; Methodology; Writing - Review & Editing. **Francesca Sansó-Elle** - Data Curation; Formal Analysis; Methodology;Writing - Review & Editing. **Sandra Ledesma-Corvi** - Data Curation; Formal Analysis; Methodology; Writing - Review & Editing. **M. Julia García-Fuster** - Conceptualization; Data Curation; Funding Acquisition; Project Administration; Resources; Original Draft Preparation; Writing - Review & Editing.

All authors contributed to and have approved the final manuscript.

## Availability of data and materials

The datasets used and/or analyzed during the current study could be found uploaded in CORA Repositori de Dades de Recerca (https://doi.org/10.34810/DATA4073).

## Declarations

### Ethics approval and consent to participate

Experimental procedures were conducted according to the ethical guidelines for the care and use of laboratory animals. Experiments were approved by the Local Bioethical Committee (CEEA 233-03-24; University of the Balearic Islands) and the regional Government (SSBA 11/2024 AEXP; Conselleria Medi Ambient, Agricultura i Pesca, Direcció General Agricultura i Ramaderia, Govern de les Illes Balears).

### Consent for publication

Not applicable.

## Supplementary Materials

The Supplementary Materials associated with this article, which includes Fig. S1-S6 and Tables S1-S5 can be found, in the online version.

