## Supplemental Materials for "Sex- and anesthetic-dependent effects of electroconvulsive seizures during adolescence in male and female rats"

### Supplementary Materials

**Fig. S1. Basal performance in the forced-swim test prior to any treatment.** Data represents the time (s) spent immobile, climbing or swimming in the forced-swim test as observed prior to any treatment (PND 43) for male and female adolescent rats of all 3 Studies combined (see Fig. 1). Experimental groups: adolescent male (n = 34) and female (n = 30) rats. Unpaired two-tailed *t*-tests were statistically significant for immobility ($t = 2.15$, $df = 62$, $*p = 0.036$) and swimming ($t = 3.06$, $df = 62$, $**p = 0.003$), but not for climbing ($t = 1.31$, $df = 62$, $p = 0.194$). These basal values were used to counterbalance rats in different treatment groups.

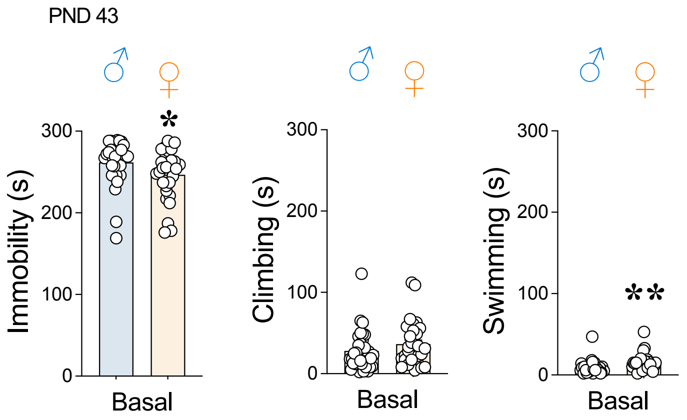


**Fig. S2. Complementary forced-swim test results following 3- and 7-days post-treatment.** Data represents the time (s) spent immobile, climbing or swimming in the forced-swim test as observed **A** 3-days or **B** 7-days pos-treatment for male and female adolescent rats from Study 1.1 (see Fig. 1). Groups of treatment: SHAM-male (n = 9); 35 mA-male (n = 8); 45 mA-male (n = 8); 95 mA-male (n = 5); SHAM-female (n = 7); 35 mA-female (n = 7); 45 mA-female (n = 8); 95 mA-female (n = 7). Two-way ANOVAs with biological sex and treatment as independent variables did not find any significant effects (see Table 1 for more details).

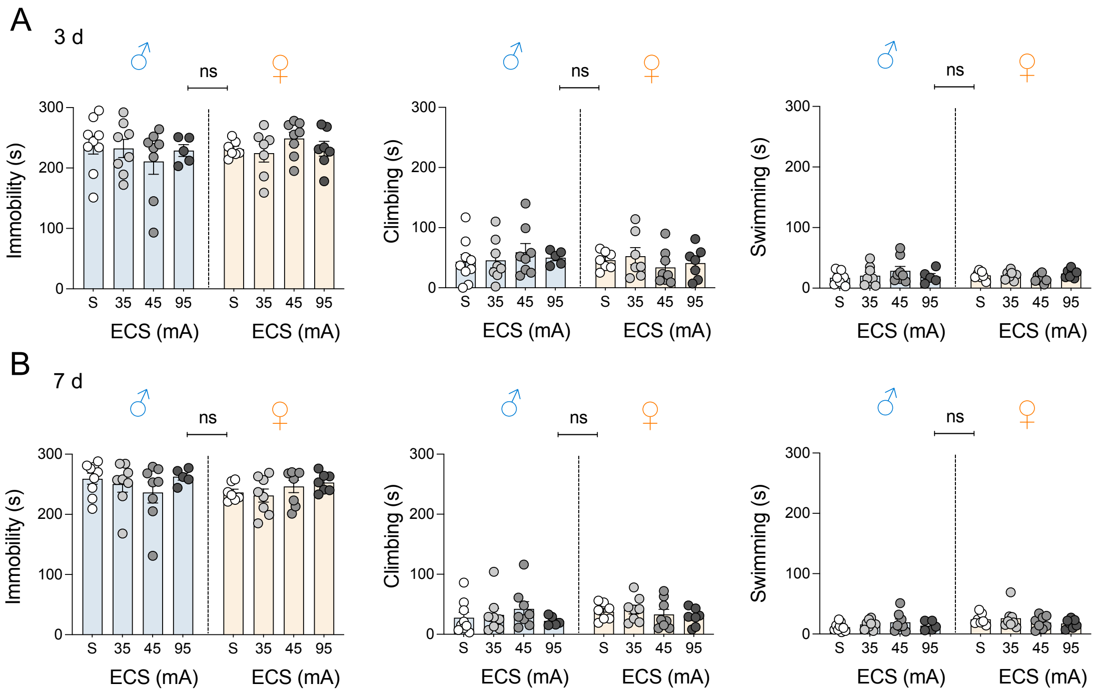


**Table S1.** Two-way ANOVAs analyses (independent variables as labeled) including F (DFn, DFd) and $p$ values, for data represented in Fig. 2 and Fig. S2. Color-shadow boxes represent statistically significant comparisons for the variables under study.

| **Fig. 2B** | **Biological Sex** | **Dose intensity of ECS** | **Sex x Dose** |
| --- | --- | --- | --- |
| Tonic (s) | $F (1, 79) = 1.59; p = 0.211$ | $F (2, 79) = 2.95; p = 0.058$ | $F (2, 79) = 0.16; p = 0.854$ |
| Clonic (s) | $F (1, 79) = 3.43; p = 0.068$ | $F (2, 79) = 4.87; p = 0.010$ | $F (2, 79) = 1.66; p = 0.197$ |
| Recovery (s) | $F (1, 79) = 0.35; p = 0.557$ | $F (2, 79) = 3.76; p = 0.028$ | $F (2, 79) = 0.28; p = 0.760$ |
| **Fig. 2C** | **Biological Sex** | **Treatment** | **Sex x Treatment** |
| Immobility (s) - 1 d | $F (1, 52) = 0.01; p = 0.608$ | $F (3, 52) = 5.07; p = 0.004$ | $F (3, 52) = 0.62; p = 0.608$ |
| Climbing (s) - 1 d | $F (1, 52) = 0.14; p = 0.706$ | $F (3, 52) = 4.97; p = 0.004$ | $F (3, 52) = 1.07; p = 0.370$ |
| Swimming (s) - 1 d | $F (1, 52) = 1.00; p = 0.321$ | $F (3, 52) = 1.60; p = 0.200$ | $F (3, 52) = 0.65; p = 0.587$ |
| **Fig. S2A** | **Biological Sex** | **Treatment** | **Sex x Treatment** |
| Immobility (s) - 3 d | $F (1, 51) = 0.42; p = 0.521$ | $F (3, 51) = 0.07; p = 0.976$ | $F (3, 51) = 1.20; p = 0.321$ |
| Climbing (s) - 3 d | $F (1, 51) = 0.56; p = 0.459$ | $F (3, 51) = 0.81; p = 0.496$ | $F (3, 51) = 0.05; p = 0.984$ |
| Swimming (s) - 3 d | $F (1, 51) = 0.07; p = 0.793$ | $F (3, 51) = 0.22; p = 0.881$ | $F (3, 51) = 1.81; p = 0.157$ |

| **Fig. S2B** | **Biological Sex** | **Treatment** | **Sex x Treatment** |
| --- | --- | --- | --- |
| Immobility (s) - 7 d | $F (1, 52) = 1.68; p = 0.201$ | $F (3, 52) = 0.87; p = 0.464$ | $F (3, 52) = 0.90; p = 0.447$ |
| Climbing (s) - 7 d | $F (1, 52) = 0.37; p = 0.548$ | $F (3, 52) = 0.68; p = 0.567$ | $F (3, 52) = 0.53; p = 0.665$ |
| Swimming (s) - 7 d | $F (1, 52) = 4.82; p = 0.033$ | $F (3, 52) = 0.53; p = 0.667$ | $F (3, 52) = 1.07; p = 0.369$ |
| **Fig. 2D** | **Biological Sex** | **Treatment** | **Sex x Treatment** |
| Grooming (s) - 1 d | $F (1, 49) = 1.59; p = 0.214$ | $F (3, 49) = 1.70; p = 0.180$ | $F (3, 49) = 0.93; p = 0.431$ |
| **Fig. 2E** | **Biological Sex** | **Treatment** | **Sex x Treatment** |
| Food intake (g) - 3 d | $F (1, 50) = 0.09; p = 0.766$ | $F (3, 50) = 2.18; p = 0.102$ | $F (3, 50) = 0.06; p = 0.979$ |
| Distance (cm) - 3 d | $F (1, 50) = 5.69; p = 0.021$ | $F (3, 50) = 6.06; p = 0.001$ | $F (3, 50) = 2.39; p = 0.080$ |

**Table S2.** Two-way ANOVAs analyses (independent variables as labeled) including F (DFn, DFd) and $p$ values, for data represented in Fig. 3A-F and Fig. S3. Color-shadow boxes represent statistically significant comparisons for the variables under study.

| **Fig. 3A - Ketamine** | **Biological Sex** | **Dose of anesthetic** | **Sex x Dose** |
| --- | --- | --- | --- |
| Onset of LORR (min) | $F (1, 17) = 3.87; p = 0.066$ | $F (1, 17) = 2.33; p = 0.145$ | $F (1, 17) = 0.02; p = 0.882$ |
| Duration of LORR (min) | $F (1, 17) = 37.54; p < 0.001$ | $F (1, 17) = 25.41; p < 0.001$ | $F (1, 17) = 11.05; p = 0.004$ |
| **Fig. 3C - Propofol** | **Biological Sex** | **Dose of anesthetic** | **Sex x Dose** |
| Onset of LORR (min) | $F (1, 25) = 1.01; p = 0.327$ | $F (1, 25) = 33.27; p < 0.001$ | $F (1, 25) = 1.16; p = 0.293$ |
| Duration of LORR (min) | $F (1, 25) = 28.09; p < 0.001$ | $F (1, 25) = 81.43; p < 0.001$ | $F (1, 25) = 7.67; p = 0.010$ |
| **Fig. 3E and S3 - Ketamine** | **Biological Sex** | **Treatment** | **Sex x Treatment** |
| Immobility (s) - 1 d | $F (1, 37) = 0.87; p = 0.357$ | $F (3, 37) = 0.81; p = 0.498$ | $F (3, 37) = 3.81; p = 0.018$ |
| Climbing (s) - 1 d | $F (1, 37) = 1.35; p = 0.253$ | $F (3, 37) = 1.15; p = 0.343$ | $F (3, 37) = 4.26; p = 0.011$ |
| Swimming (s) - 1 d | $F (1, 37) = 0.82; p = 0.370$ | $F (3, 37) = 0.45; p = 0.722$ | $F (3, 37) = 0.40; p = 0.756$ |
| **Fig. 3F and S3 - Propofol** | **Biological Sex** | **Treatment** | **Sex x Treatment** |
| Immobility (s) - 1 d | $F (1, 39) = 0.36; p = 0.554$ | $F (2, 39) = 0.81; p = 0.454$ | $F (2, 39) = 0.65; p = 0.530$ |
| Climbing (s) - 1 d | $F (1, 39) = 0.11; p = 0.746$ | $F (2, 39) = 0.68; p = 0.514$ | $F (2, 39) = 0.61; p = 0.551$ |
| Swimming (s) - 1 d | $F (1, 39) = 2.38; p = 0.131$ | $F (2, 39) = 0.61; p = 0.550$ | $F (2, 39) = 0.40; p = 0.671$ |
| **Fig. 3G and S3 - Ketamine** | **Biological Sex** | **Treatment** | **Sex x Treatment** |
| Food intake (g) - 3 d | $F (1, 37) = 1.06; p = 0.309$ | $F (3, 37) = 1.59; p = 0.208$ | $F (3, 37) = 1.68; p = 0.188$ |
| Latency to food (s) - 3 d | $F (1, 37) = 1.15; p = 0.291$ | $F (3, 37) = 0.34; p = 0.793$ | $F (3, 37) = 0.24; p = 0.871$ |
| Distance (cm) - 3 d | $F (1, 37) = 1.11; p = 0.299$ | $F (3, 37) = 0.42; p = 0.740$ | $F (3, 37) = 1.09; p = 0.364$ |
| **Fig. 3H and S3 - Propofol** | **Biological Sex** | **Treatment** | **Sex x Treatment** |
| Food intake (g) - 3 d | $F (1, 39) = 1.13; p = 0.295$ | $F (2, 39) = 0.02; p = 0.983$ | $F (2, 39) = 3.51; p = 0.040$ |
| Latency to food (s) - 3 d | $F (1, 39) = 0.20; p = 0.658$ | $F (2, 39) = 0.29; p = 0.748$ | $F (2, 39) = 1.43; p = 0.253$ |
| Distance (cm) - 3 d | $F (1, 39) = 7.71; p = 0.008$ | $F (2, 39) = 3.11; p = 0.056$ | $F (2, 39) = 0.50; p = 0.609$ |

**Fig. S3. Complementary behavioral results following anesthetic treatment.** Data represents the particular behavior as measured post-ketamine or propofol treatment for male and female adolescent rats from Study 2.1 and 2.2 respectively (see Fig. 1) and complementary to Fig. 3A-F. **A-B** Data from the forced-swim test as measured 1-day post-treatment. **C-D** Data from the novelty suppressed feeding test as measured 3-day post-treatment. Groups of ketamine treatment (Study 2.1): Vehicle-male (n = 5); 20 mg/kg ketamine-male (n = 6); 50 mg/kg ketamine-male (n = 6); 75 mg/kg ketamine-male (n = 6); vehicle-female (n = 6); 20 mg/kg ketamine-female (n = 6); 50 mg/kg ketamine-female (n = 5); 75 mg/kg ketamine-female (n = 5). Groups of propofol treatment (Study 2.2): Vehicle-male (n = 9); 50 mg/kg propofol-male (n = 10); 75 mg/kg propofol-male (n = 7); vehicle-female (n = 7); 50 mg/kg propofol-female (n = 6); 75 mg/kg propofol-female (n = 6). Table S2 shows the details of the two-way ANOVAs with biological sex and treatment as independent variables.

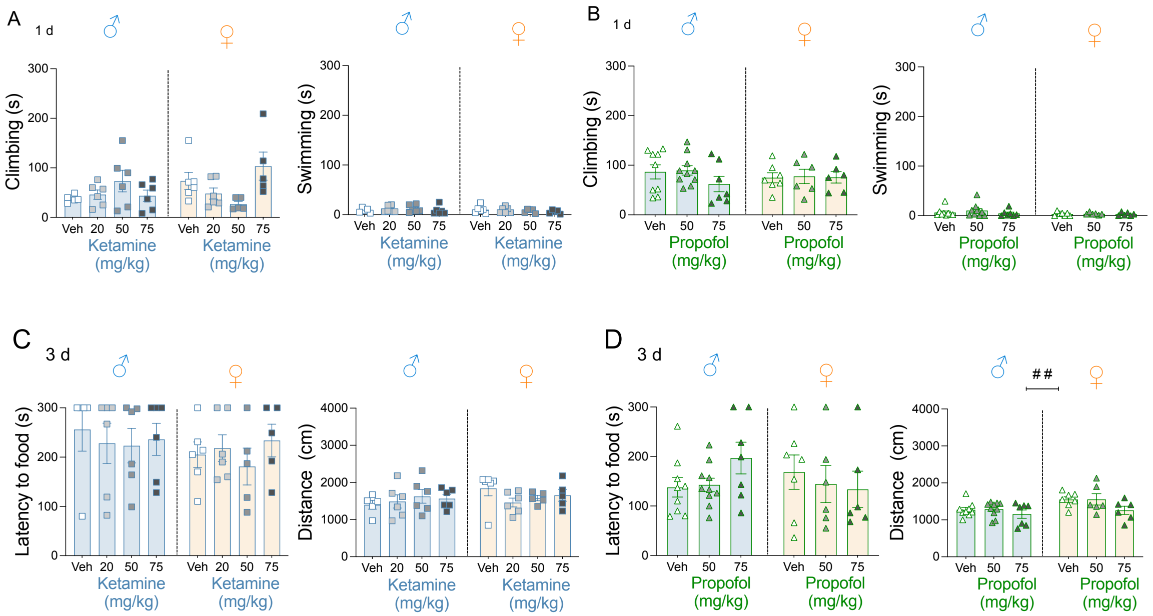



**Table S3.** Two-way ANOVAs analyses (independent variables as labeled) including F (DFn, DFd) and $p$ values, for data represented in Fig. 3G and Fig. S4. Color-shadow boxes represent statistically significant comparisons for the variables under study.

| **Fig. 3G and S4 - Ketamine** | **Biological Sex** | **Treatment** | **Sex x Treatment** |
| --- | --- | --- | --- |
| Time (s) find target - 30 d | $F (1, 37) = 2.77; p = 0.105$ | $F (3, 37) = 0.85; p = 0.475$ | $F (3, 37) = 0.53; p = 0.661$ |
| Time (s) resolve maze - 30 d | $F (1, 37) = 2.78; p = 0.104$ | $F (3, 37) = 1.80; p = 0.163$ | $F (3, 37) = 1.67; p = 0.191$ |
| Time (s) find target - 31 d | $F (1, 37) = 5.47; p = 0.025$ | $F (3, 37) = 0.29; p = 0.832$ | $F (3, 37) = 0.85; p = 0.474$ |
| Time (s) resolve maze - 31 d | $F (1, 37) = 2.45; p = 0.126$ | $F (3, 37) = 1.19; p = 0.326$ | $F (3, 37) = 1.86; p = 0.154$ |
| **Fig. 3G and S4 - Propofol** | **Biological Sex** | **Treatment** | **Sex x Treatment** |
| Time (s) find target - 30 d | $F (1, 39) = 1.46; p = 0.235$ | $F (2, 39) = 0.07; p = 0.929$ | $F (2, 39) = 0.17; p = 0.847$ |
| Time (s) resolve maze - 30 d | $F (1, 39) = 2.15; p = 0.151$ | $F (2, 39) = 1.03; p = 0.366$ | $F (2, 39) = 0.89; p = 0.418$ |
| Time (s) find target - 31 d | $F (1, 39) = 1.18; p = 0.283$ | $F (2, 39) = 1.97; p = 0.153$ | $F (2, 39) = 0.95; p = 0.396$ |
| Time (s) resolve maze - 31 d | $F (1, 39) = 2.11; p = 0.154$ | $F (2, 39) = 1.40; p = 0.260$ | $F (2, 39) = 0.28; p = 0.761$ |

**Fig. S4. Complementary behavioral results following anesthetic treatment as measured in adulthood.** Data represents measurements of cognitive performance in adulthood as observed 30- or 31-days post- **A-B** ketamine or **C-D** propofol treatment in male and female adolescent rats from Study 2.1 and 2.2 respectively (see Fig. 1) and complementary to Fig. 3G. Groups of ketamine treatment (Study 2.1): Vehicle-male (n = 5); 20 mg/kg ketamine-male (n = 6); 50 mg/kg ketamine-male (n = 6); 75 mg/kg ketamine-male (n = 6); vehicle-female (n = 6); 20 mg/kg ketamine-female (n = 6); 50 mg/kg ketamine-female (n = 5); 75 mg/kg ketamine-female (n = 5). Groups of propofol treatment (Study 2.2): Vehicle-male (n = 9); 50 mg/kg propofol-male (n = 10); 75 mg/kg propofol-male (n = 7); vehicle-female (n = 7); 50 mg/kg propofol-female (n = 6); 75 mg/kg propofol-female (n = 6). Table S2: two-way ANOVAs with biological sex and treatment as independent variables.

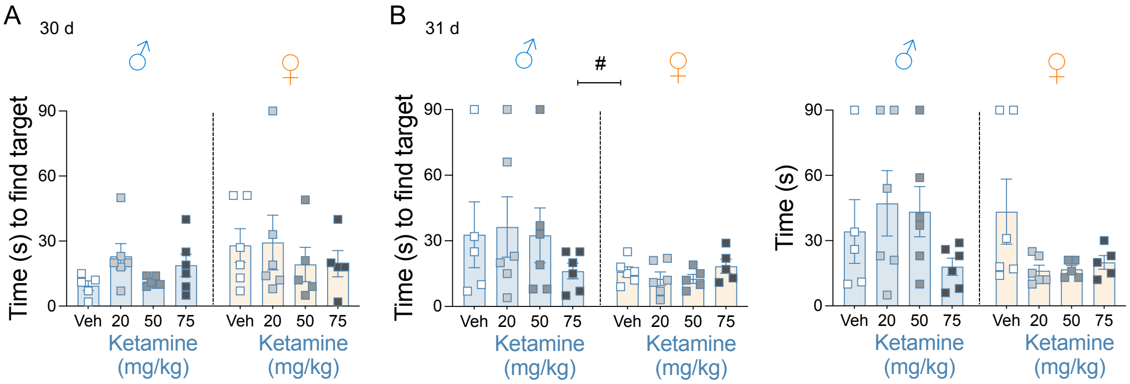

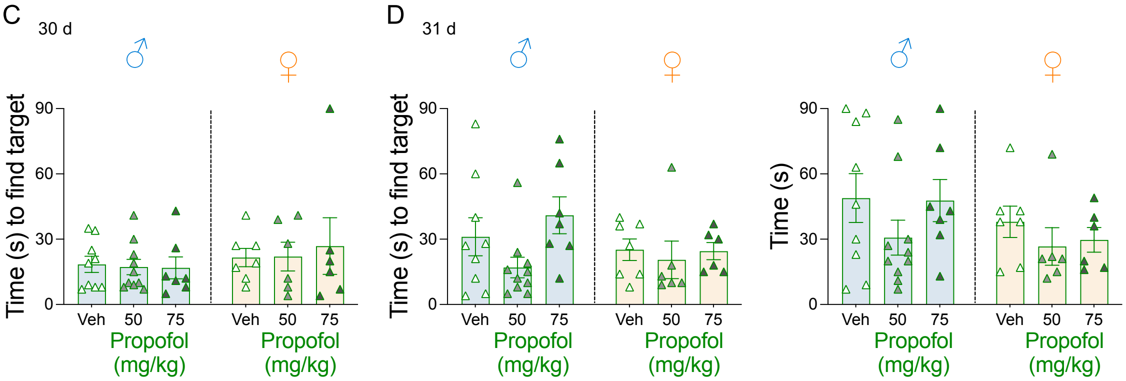


**Table S4.** Two-way ANOVAs analyses (independent variables as labeled) including F (DFn, DFd) and $p$ values, for data represented in Fig. 5A-D and Fig. S5. Color-shadow boxes represent statistically significant comparisons for the variables under study.

| Fig. 5A | Pre-treatment (Veh. vs. Ket) | Treatment (SHAM vs. ECS) | Pre-treatment x Treatment |
| --- | --- | --- | --- |
| Immobility (s) - 1 d - Male rats | $F (1, 22) = 0.05; p = 0.822$ | $F (1, 22) = 6.54; p = 0.018$ | $F (1, 22) = 0.01; p = 0.959$ |
| Immobility (s) - 1 d - Female rats | $F (1, 28) = 8.06; p = 0.008$ | $F (1, 28) = 3.56; p = 0.070$ | $F (1, 28) = 8.49; p = 0.007$ |
| **Fig. 5B** | **Pre-treatment (Veh. vs. Pro)** | **Treatment (SHAM vs. ECS)** | **Pre-treatment x Treatment** |
| Immobility (s) - 1 d - Male rats | $F (1, 24) = 0.87; p = 0.359$ | $F (1, 24) = 16.19; p < 0.001$ | $F (1, 24) = 0.37; p = 0.549$ |
| Immobility (s) - 1 d - Female rats | $F (1, 20) = 1.38; p = 0.255$ | $F (1, 20) = 5.02; p = 0.037$ | $F (1, 20) = 1.05; p = 0.319$ |
| **Fig. 5C and S5A** | **Pre-treatment (Veh. vs. Ket)** | **Treatment (SHAM vs. ECS)** | **Pre-treatment x Treatment** |
| Time (min) - 3 d - Male rats | $F (1, 22) = 1.03; p = 0.321$ | $F (1, 22) = 0.01; p = 0.967$ | $F (1, 22) = 1.32; p = 0.264$ |
| Time (min) - 3 d - Female rats | $F (1, 28) = 0.02; p = 0.897$ | $F (1, 28) = 1.54; p = 0.224$ | $F (1, 28) = 0.38; p = 0.545$ |
| Number of errors - 3 d - Male rats | $F (1, 22) = 1.60; p = 0.219$ | $F (1, 22) = 0.02; p = 0.903$ | $F (1, 22) = 0.01; p = 0.985$ |
| Number of errors - 3 d - Female rats | $F (1, 28) = 0.04; p = 0.836$ | $F (1, 28) = 2.13; p = 0.156$ | $F (1, 28) = 2.92; p = 0.098$ |
| **Fig. 5D and S5B** | **Pre-treatment (Veh. vs. Pro)** | **Treatment (SHAM vs. ECS)** | **Pre-treatment x Treatment** |
| Time (min) - 3 d - Male rats | $F (1, 24) = 0.23; p = 0.635$ | $F (1, 24) = 0.94; p = 0.341$ | $F (1, 24) = 0.09; p = 0.767$ |
| Time (min) - 3 d - Female rats | $F (1, 20) = 1.34; p = 0.262$ | $F (1, 20) = 0.11; p = 0.747$ | $F (1, 20) = 0.04; p = 0.853$ |
| Number of errors - 3 d - Male rats | $F (1, 24) = 0.08; p = 0.774$ | $F (1, 24) = 0.82; p = 0.374$ | $F (1, 24) = 0.06; p = 0.811$ |
| Number of errors - 3 d - Female rats | $F (1, 20) = 0.24; p = 0.628$ | $F (1, 20) = 0.14; p = 0.711$ | $F (1, 20) = 0.07; p = 0.797$ |

**Fig. S5. Complementary 8-arm radial maze results following 3-days post-treatment.** Data represents measurements of cognitive performance in adolescence as observed 3-days after the combined treatment of **A** ketamine or **B** propofol with ECS (vs. SHAM) in adolescent male and female rats. This data is complementary to Fig. 5C-D. Table S4 shows the details of the two-way ANOVAs.

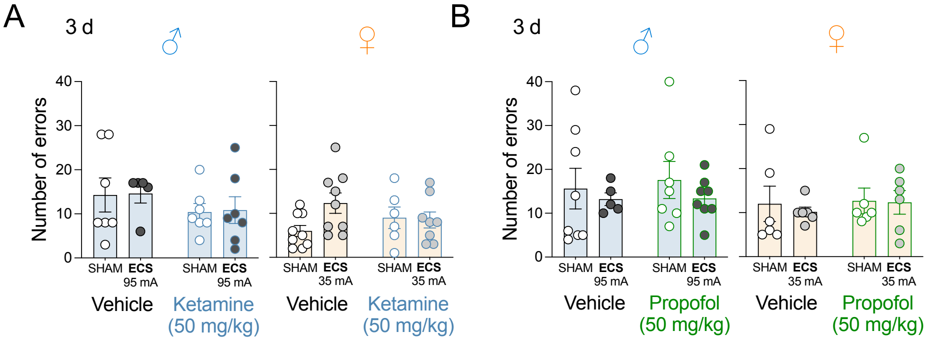


**Table S5.** Two-way ANOVAs analyses (independent variables as labeled) including F (DFn, DFd) and $p$ values, for data represented in Fig. 5E-H and Fig. S6. Color-shadow boxes represent statistically significant comparisons for the variables under study.

| **Fig. S6A-B** | **Pre-treatment (Veh. vs. Ket)** | **Treatment (SHAM vs. ECS)** | **Pre-treatment x Treatment** |
| --- | --- | --- | --- |
| Time (s) find target - 30 d - Male rats | $F (1, 22) = 2.22; p = 0.150$ | $F (1, 22) = 3.18; p = 0.089$ | $F (1, 22) = 0.73; p = 0.403$ |
| Time (s) find target - 30 d - Female rats | $F (1, 28) = 0.32; p = 0.579$ | $F (1, 28) = 0.03; p = 0.859$ | $F (1, 28) = 0.01; p = 0.978$ |
| Time (s) find target - 31 d - Male rats | $F (1, 22) = 0.04; p = 0.852$ | $F (1, 22) = 0.01; p = 0.965$ | $F (1, 22) = 6.78; p = 0.016$ |
| Time (s) find target - 31 d - Female rats | $F (1, 28) = 0.08; p = 0.774$ | $F (1, 28) = 0.26; p = 0.617$ | $F (1, 28) = 0.26; p = 0.613$ |
| **Fig. S6C-D** | **Pre-treatment (Veh. vs. Pro)** | **Treatment (SHAM vs. ECS)** | **Pre-treatment x Treatment** |
| Time (s) find target - 30 d - Male rats | $F (1, 24) = 1.28; p = 0.270$ | $F (1, 24) = 0.35; p = 0.559$ | $F (1, 24) = 0.01; p = 0.937$ |
| Time (s) find target - 30 d - Female rats | $F (1, 20) = 3.96; p = 0.061$ | $F (1, 20) = 2.40; p = 0.137$ | $F (1, 20) = 3.74; p = 0.067$ |
| Time (s) find target - 31 d - Male rats | $F (1, 24) = 1.28; p = 0.270$ | $F (1, 24) = 4.64; p = 0.041$ | $F (1, 24) = 0.04; p = 0.847$ |
| Time (s) find target - 31 d - Female rats | $F (1, 20) = 0.01; p = 0.925$ | $F (1, 20) = 0.96; p = 0.339$ | $F (1, 20) = 0.31; p = 0.584$ |
| **Fig. 5E** | **Pre-treatment (Veh. vs. Ket)** | **Treatment (SHAM vs. ECS)** | **Pre-treatment x Treatment** |
| Time (s) resolve maze - 30 d - Male rats | $F (1, 22) = 0.69; p = 0.415$ | $F (1, 22) = 0.75; p = 0.395$ | $F (1, 22) = 0.61; p = 0.444$ |
| Time (s) resolve maze - 30 d - Female rats | $F (1, 28) = 0.01; p = 0.999$ | $F (1, 28) = 0.01; p = 0.939$ | $F (1, 28) = 0.14; p = 0.709$ |
| **Fig. 5F** | **Pre-treatment (Veh. vs. Pro)** | **Treatment (SHAM vs. ECS)** | **Pre-treatment x Treatment** |
| Time (s) resolve maze - 30 d - Male rats | $F (1, 24) = 0.18; p = 0.676$ | $F (1, 24) = 0.18; p = 0.676$ | $F (1, 24) = 0.78; p = 0.385$ |
| Time (s) resolve maze - 30 d - Female rats | $F (1, 20) = 1.07; p = 0.314$ | $F (1, 20) = 1.62; p = 0.218$ | $F (1, 20) = 0.53; p = 0.475$ |
| **Fig. 5G** | **Pre-treatment (Veh. vs. Ket)** | **Treatment (SHAM vs. ECS)** | **Pre-treatment x Treatment** |
| Time (s) resolve maze - 31 d - Male rats | $F (1, 22) = 2.96; p = 0.100$ | $F (1, 22) = 0.26; p = 0.616$ | $F (1, 22) = 3.25; p = 0.085$ |
| Time (s) resolve maze - 31 d - Female rats | $F (1, 28) = 1.85; p = 0.185$ | $F (1, 28) = 1.13; p = 0.297$ | $F (1, 28) = 0.94; p = 0.341$ |
| **Fig. 5H** | **Pre-treatment (Veh. vs. Pro)** | **Treatment (SHAM vs. ECS)** | **Pre-treatment x Treatment** |
| Time (s) resolve maze - 31 d - Male rats | $F (1, 24) = 0.92; p = 0.347$ | $F (1, 24) = 12.18; p = 0.002$ | $F (1, 24) = 0.01; p = 0.950$ |
| Time (s) resolve maze - 31 d - Female rats | $F (1, 20) = 0.95; p = 0.340$ | $F (1, 20) = 0.62; p = 0.441$ | $F (1, 20) = 0.09; p = 0.772$ |

**Fig. S6. Complementary Barnes maze results following 30- and 31-days post-treatment during adulthood.** Data represents measurements of cognitive performance in adulthood as observed 30- and 31-days after the combined adolescent treatment of **A-B** ketamine or **C-D** propofol with ECS (vs. SHAM). This data is complementary to Fig. 5E-H. Table S5 shows the details of the two-way ANOVAs.

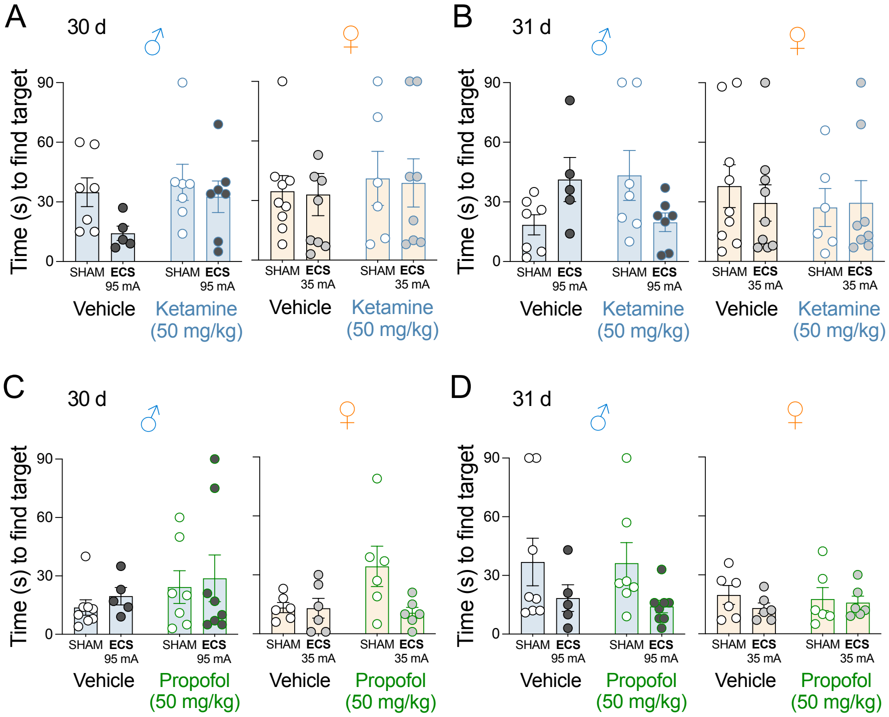

A
30 d
♂
♀
Time (s) to find target
90
60
30
0
SHAM
ECS 95 mA
SHAM
ECS 95 mA
Vehicle
Ketamine (50 mg/kg)
SHAM
ECS 35 mA
SHAM
ECS 35 mA
Vehicle
Ketamine (50 mg/kg)
B
31 d
♂
♀
Time (s) to find target
90
60
30
0
SHAM
ECS 95 mA
SHAM
ECS 95 mA
Vehicle
Ketamine (50 mg/kg)
SHAM
ECS 35 mA
SHAM
ECS 35 mA
Vehicle
Ketamine (50 mg/kg)
C
30 d
♂
♀
Time (s) to find target
90
60
30
0
SHAM
ECS 95 mA
SHAM
ECS 95 mA
Vehicle
Propofol (50 mg/kg)
SHAM
ECS 35 mA
SHAM
ECS 35 mA
Vehicle
Propofol (50 mg/kg)
D
31 d
♂
♀
Time (s) to find target
90
60
30
0
SHAM
ECS 95 mA
SHAM
ECS 95 mA
Vehicle
Propofol (50 mg/kg)
SHAM
ECS 35 mA
SHAM
ECS 35 mA
Vehicle
Propofol (50 mg/kg)
